# APOL6 gates cGAS nuclear export to suppress anti-tumor immunity

**DOI:** 10.64898/2026.12.07.771720

**Authors:** Kanella Prodromidou, Yuling Ma, Sheethal U Nagalakshmi, Athanasios Ploumakis, Nikolas Kalavros, Giulia Cheloni, Monika Vyas, David Avigan, Frank J Slack, Ioannis S Vlachos

## Abstract

Tumor cells subvert innate immune sensing through cell-intrinsic programmes that prevent effective anti-tumor responses. Although the cGAS-type I interferon (IFN-I) pathway is a central determinant of tumor immunogenicity, the mechanisms controlling nucleocytoplasmic trafficking of the DNA sensor cGAS remain unclear. Here we show that Apolipoprotein L6 (APOL6), a lipid metabolic protein upregulated in gastric tumor epithelia, functions as a nuclear suppressor of the cGAS–IFN-I pathway. APOL6 accumulates in the nucleus of gastric cancer cells, where it sequesters importin α to block CRM1-dependent export of cGAS, trapping it in a restrained nuclear state and preventing cytoplasmic cGAMP production and IFN-I activation. *APOL6* silencing unleashes the cGAS–IFN-I axis, drives robust IFNβ production and interferon-stimulated gene expression, and translates directly into enhanced cytotoxic CD8⁺ T cell killing, elevated perforin release, and spatially coordinated remodeling of the immune synapse, as resolved by single-cell surface proteomics. Validated across gastric cancer patient tissue and human co-culture models, these findings define the metabolic protein *APOL6* as a tumor-intrinsic suppressor of nuclear cGAS export through a previously unrecognized importin α-dependent mechanism, with implications for restoring innate immune sensing in immunosuppressive tumors.

## INTRODUCTION

The immune system serves as the body’s primary defense against malignancy, with cytotoxic T lymphocytes, natural killer (NK) cells and other immune effectors constantly monitoring for and eliminating aberrant cells. However, cancer cells are not passive targets, as tumors evolve, they continuously reshape the TME through intricate molecular crosstalk, co-opting immune signals and remodeling cellular interactions to establish a permissive niche that progressively undermines the surveillance machinery designed to contain them ^1^. These evasion strategies are actively orchestrated through tumor-intrinsic functional and phenotypic reprogramming, driven by chromosomal instability, epigenetic remodeling, differential gene expression, and broad alterations to the secretome and metabolome, and further amplified by reciprocal signals from stromal, vascular, and immune cell populations within the TME, collectively shaping a dynamic and adaptive immunosuppressive landscape ^2–4^.

The recognition that tumors actively suppress anti-tumor immunity has driven the development of immune checkpoint inhibitors (ICIs), which have revolutionized cancer treatment by blocking co-inhibitory receptors such as PD-1, CTLA-4, and LAG-3 and their ligands. These therapeutics aim to reactivate tumor-targeting immunity by releasing the molecular brakes that cancer cells exploit to dampen immune responses. Yet despite these advances, objective response rates typically range between 20–40% even in responsive malignancies such as melanoma and non-small-cell lung cancer (NSCLC). This clinical reality reflects the underlying complexity of tumor immune evasion and points to intrinsic and adaptive resistance mechanisms that extend far beyond the PD-1/PD-L1 axis, underscoring the need for complementary predictive biomarkers and novel therapeutic targets ^5,6^.

A deeper mechanistic understanding of tumor-intrinsic immunosuppressive programs is therefore needed to identify these vulnerabilities. This challenge is particularly acute in gastric cancer, a highly immunosuppressive malignancy in which conventional ICI approaches have shown insufficient and inconsistent clinical benefit, and where resistance mechanisms remain incompletely understood ^7^.

The cGAS (cyclic GMP-AMP synthase) –IFN-I pathway constitutes a central axis linking intracellular DNA sensing to innate immune activation, and its dysregulation is increasingly recognized as a determinant of tumor immunogenicity and immunotherapy response. Although well characterized as a sensor of cytosolic DNA, cGAS nuclear localization is now established, where it is held in a catalytically restrained state through association with the nucleosome units H2A–H2B ^8,9^. However, the processes governing its release and export to the cytosol, where it can initiate IFN-I signaling, remain incompletely understood^10,11^. cGAS release into the soluble nucleus has been observed in viral infection, suggestive of a process initiating interferon-based immunity ^12^.

Applying our previously published in silico framework for the systematic identification of candidate immunomodulatory genes, *APOL6*, a member of the apolipoprotein L family, emerged as a top-ranked candidate, with expression changes due to somatic non-coding mutations significantly associated with alterations in immune cell infiltration within the gastric tumor microenvironment (TME) ^13^. Apolipoproteins serve as structural and functional components of lipoprotein particles, acting as lipid carriers central to lipid metabolism and broader metabolic regulation ^14,15^. The *apolipoprotein L* (*APOL*) gene family, comprising six members, is hypothesized to represent a cluster of innate immunity genes, supported by evidence of rapid evolutionary divergence in primates and transcriptional upregulation in response to pro-inflammatory signals ^16,17^. APOL1 is the best-characterized family member, known primarily for its anti-parasitic function. Among the remaining members, APOL6 exhibits low sequence homology with its murine orthologue and, beyond its established role in the inhibition of lipolysis ^18^, has been associated with interferon and immune defense pathways ^16,19^. Despite these emerging links to innate immunity, the role of APOL6 in shaping the tumor immune landscape has not been explored. Here, we delineate the molecular mechanisms through which APOL6 suppresses anti-tumor immunity in gastric cancer, positioning it as a functionally relevant immunomodulator in the TME and revealing a previously unrecognized axis of tumor immune evasion with potential therapeutic significance.

## RESULTS

### APOL6 is upregulated in gastric cancer epithelia

To investigate the expression profile of Apolipoprotein L6 (APOL6) in cancer, we first interrogated bulk transcriptomic data from The Cancer Genome Atlas (TCGA). *APOL6* mRNA expression was broadly elevated in tumor relative to concordant normal tissue across multiple cancer types with marked increase in stomach adenocarcinoma (STAD) (Fig. 1a, Suppl Table 1). To determine which cell populations, drive *APOL6* upregulation within the gastric tumor microenvironment (TME), we analyzed *APOL6* expression in gastric tumor epithelia leveraging a publicly available single-cell RNA-sequencing (scRNA-seq) dataset of gastric cancer patients. In the original study performed by Sun, K. et al. four distinct clusters of epithelial tumor cells were identified with further characterization of two precancerous states as represented by intestinal metaplasia (IM)-enterocyte and goblet cell clusters ^20^. By UMAP construction and cluster-level expression analysis we revealed markedly enriched *APOL6* expression in precancerous and malignant cell clusters, relative to normal gastric epithelial cell types including chief cells, parietal cells and mucous cell populations (Fig. 1b–c and methods section).

**Fig. 1.**
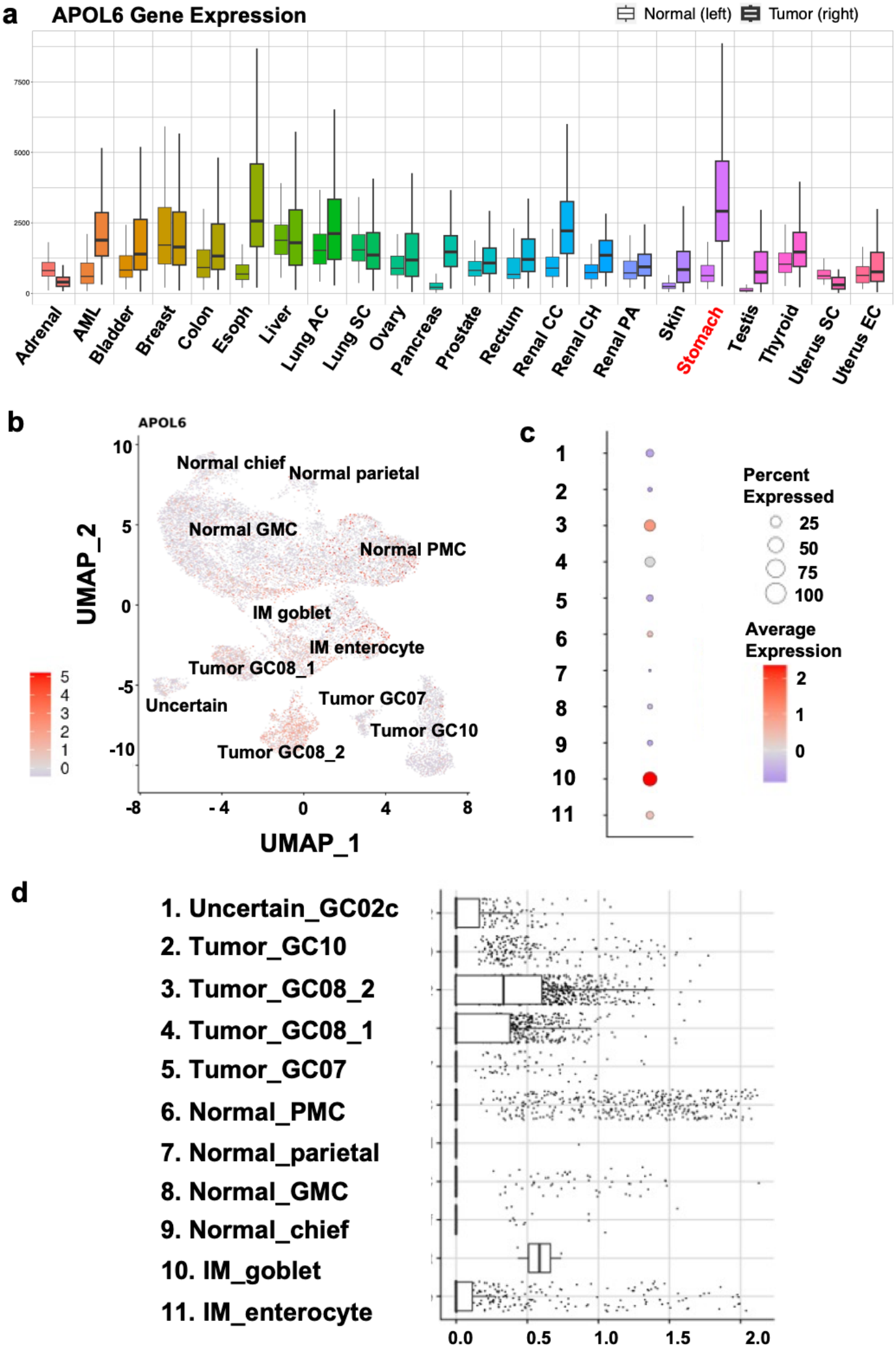
*APOL6* is upregulated across cancer types and enriched in malignant cell populations in gastric cancer. **a,** Boxplots showing *APOL6* mRNA expression across normal and tumor samples from multiple cancer types in the TCGA cohort, as retrieved from TNMplot (Bartha & Győrffy, *Br J Pharmacol*, 2026). Boxes represent the interquartile range (IQR); horizontal lines indicate the median; whiskers extend to 1.5× IQR. Across cancer types *APOL6* expression is significantly elevated in tumor relative to normal tissue (Mann–Whitney U test, p < 0.05). No significant difference is observed in breast and liver cancers. The number of samples per cancer type and full statistical details are provided in Supplementary Table 1. **b,** UMAP projection of single-cell RNA sequencing (scRNA-seq) data from gastric tissue (Sun *et al., Nat Comm*., 2022), colored by *APOL6* expression level (log-normalized counts). Annotated cell clusters include normal gastric epithelial populations (chief cells, parietal cells, GMC and PMC), intestinal metaplasia (IM)-associated goblet cells and enterocytes, gastric cancer clusters (GC07, GC08_1, GC08_2 and GC10), and an uncertain population. **c,** Dot plot showing *APOL6* expression across the annotated cell clusters in b. Dot size indicates the proportion of cells expressing *APOL6*; color intensity reflects mean expression level. Cluster name corresponds to panel d. **d,** Boxplots with overlaid single-cell data points showing the distribution of *APOL6* expression per cluster in b. Cluster identity is indicated to the left. *APOL6* expression is notably enriched in pre-cancerous IM goblet cells and gastric tumor epithelial clusters (GC08_1, GC08_2) relative to normal gastric epithelial cell types.

To examine further APOL6 expression at the protein level, we performed multiplex immunofluorescence (mIF) on gastric cancer patient tissue sections (Suppl Fig 1). All stained sections were independently evaluated by a gastrointestinal pathologist, both for histopathological assessment and for confirmation of APOL6 expression patterns across cell compartments (Suppl. Table 2). APOL6 protein expression was detected in tumor epithelial cells (Fig. 2a-c), as confirmed by co-localization with the pan-cytokeratin (PanCK) marker (Fig. 2d-e). While *APOL6* transcripts were detected across multiple TME cell populations within the tumor tissue (Suppl. Fig. 2), protein expression was confined to epithelial and stromal compartments (Fig. 2d-g, j-k), with no detectable signal in macrophages or T lymphocytes (fig.2h-I, l-o). Analysis of multiplexed immunofluorescence with unsupervised clustering across gastric tissue samples further validated the cellular distribution of APOL6 protein within the tumor microenvironment including its expression in a subset of epithelial cells (Suppl. Fig. 3). The convergence of transcriptomic upregulation specifically in epithelial tumor clusters with protein-level enrichment in the PanCK+ compartment points to a tumor cell-intrinsic role of APOL6 in gastric cancer, which we explored further.

**Fig. 2.**
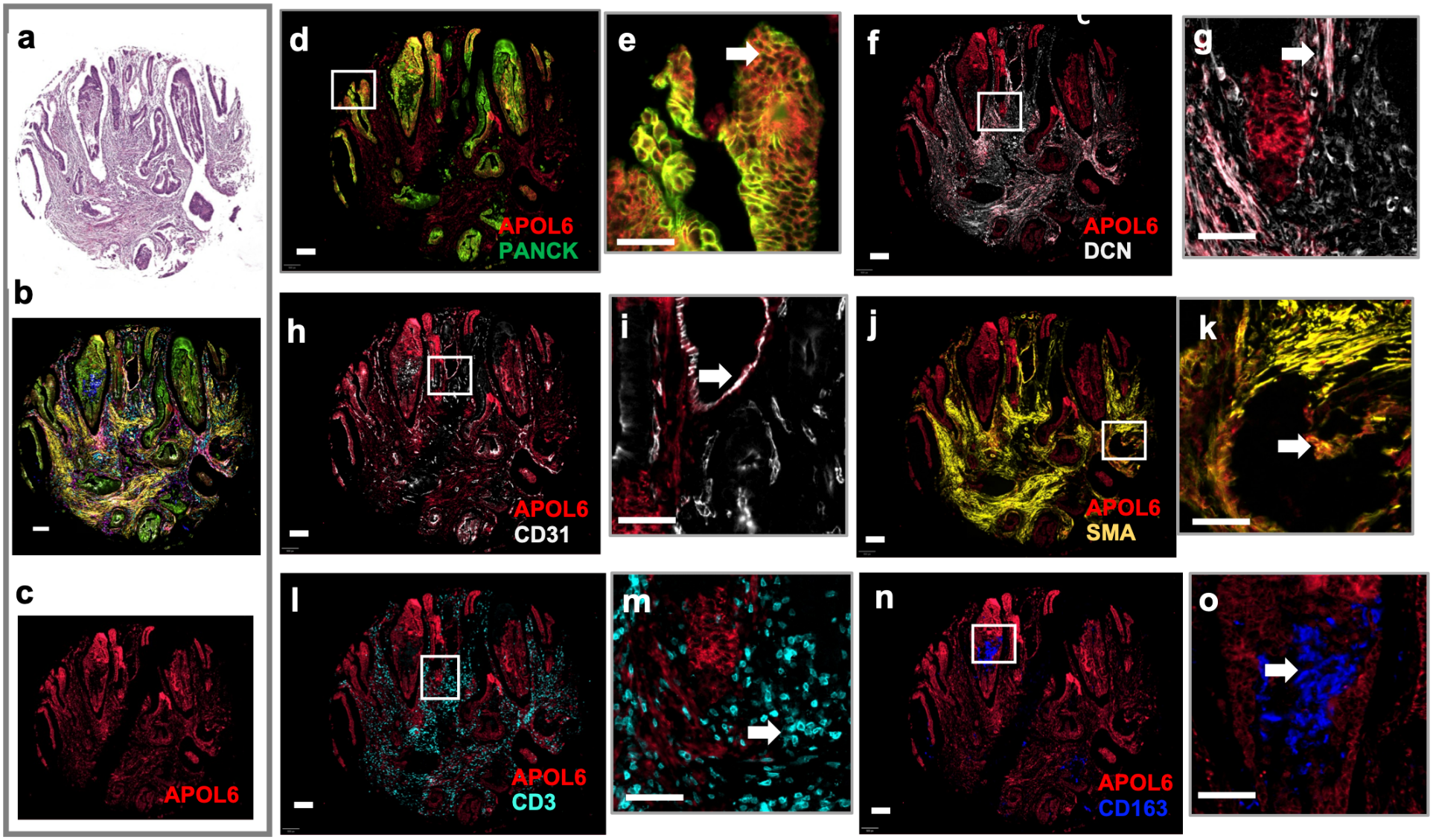
*In situ* expression of APOL6 in gastric cancer tissue. Representative histological and multiplex immunofluorescence (mIF) images from a single gastric cancer case; findings were independently evaluated across *n* = 43 cases by a qualified pathologist (Suppl Fig. 1 and Suppl. Table 2). **a,** Haematoxylin and eosin (H&E) staining of gastric cancer tissue. **b,** Composite mIF image defining the tumor microenvironment (TME); full antibody panel and channel assignments are detailed in the Methods. **c,** APOL6 expression (red) in tumor tissue. **d,** Co-localization of APOL6 (red) with pan-cytokeratin (PanCK; green), marking tumor epithelial cells. **e,** Magnified view of the boxed region in **d**. **f–o,** Spatial distribution of APOL6 across TME compartments. APOL6 (red) is expressed in tumor epithelial cells (**d, e**; PanCK, green), cancer-associated fibroblasts (**f, g**; DCN/Decorin, white) and stromal smooth muscle cells (**j, k**; α-SMA, yellow). APOL6 expression is detected in endothelial cells (**h, i**; CD31, white), not detected in macrophages (**n, o**; CD163, blue) or T lymphocytes (**l, m**; CD3, cyan). Higher-magnification insets correspond to the boxed regions in the paired overview panels. White arrows indicating positive or negative APOL6 expression in cell types. Scale bars: 250 μm (overview panels); 100 μm (magnified panels).

### APOL6 suppresses the type I interferon pathway

To investigate the functional role of APOL6 in gastric cancer, we performed siRNA-mediated silencing in the AGS gastric cancer cell line using two independent siRNAs (siRNA-1 and siRNA-2, to control for off-target effects). Successful siRNA uptake was confirmed by fluorescence microscopy using Cy3-labelled control siRNA (Fig. 3a) and silencing efficiency was validated by qRT-PCR (Suppl. Fig.4). For transcriptome analysis the samples were processed with RNA sequencing (Suppl. Fig. 5) and differentially expressed genes (DEGs) common to both siRNA conditions were used for all downstream analyses, ensuring that only robust changes were considered (Fig. 3b–c). Overrepresentation analysis of the overlapping DEGs revealed that *APOL6* silencing alters the expression of metabolic genes in gastric cancer cells (Fig. 3d). Given the well-characterized role of APOL6 in inhibiting lipolysis, the observed transcriptional changes are consistent with a reversal of this function upon knockdown. Enriched categories related to lipid metabolism included upregulation of fatty acid oxidation and oxidative phosphorylation alongside downregulation of cholesterol biosynthesis, consistent with a shift toward lipid catabolism over anabolic lipid synthesis. Likely reflecting a compensatory antioxidant response to this increased metabolic flux, we observe upregulation of glutathione metabolism and redox homeostasis pathways (Fig. 3e).

**Fig. 3.**
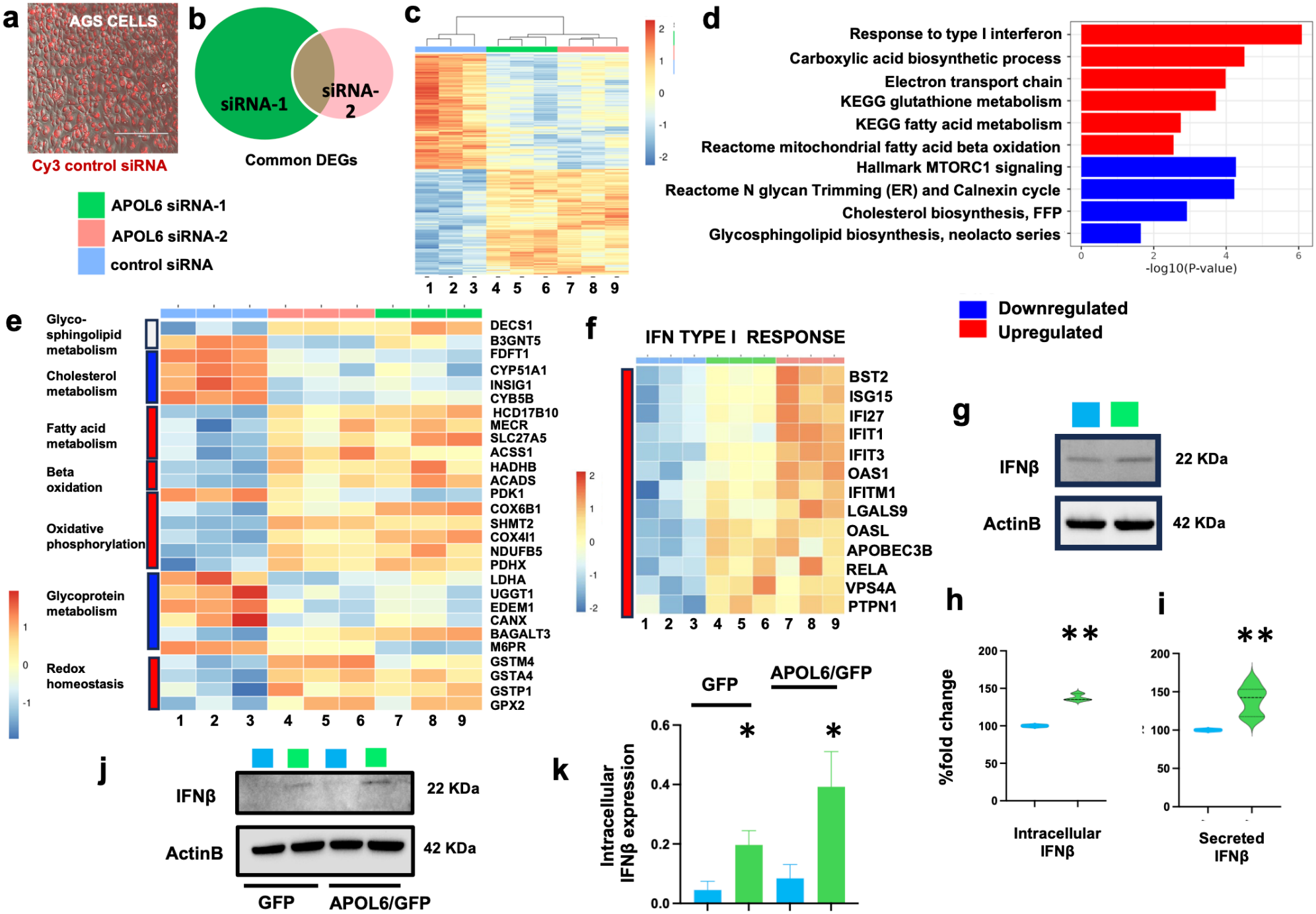
*APOL6* silencing activates type I interferon signaling. **a,** Fluorescence microscopy of AGS cells transfected with Cy3-labelled non-targeting control siRNA, confirming efficient siRNA uptake. **b,** Venn diagram of differentially expressed genes (DEGs) identified with two independent APOL6-targeting siRNAs (siRNA-1 and siRNA-2). The 295 overlapping DEGs were used for downstream analyses. **c,** Heatmap of the 295 overlapping DEGs across siRNA control, siRNA-1, and siRNA-2 conditions (n = 3 biological replicates per condition). Color scale represents row-scaled normalized expression. **d,** Bar plots showing enriched pathways upon APOL6 silencing. Red and blue bars indicate upregulated and downregulated pathways, respectively; bars represent −log10(p-value). **e,** Heatmap of DEGs following APOL6 knockdown. Red or blue bars on the left denote upregulated or downregulated lipid metabolism categories, respectively. Color scale represents row-scaled normalized expression. **f,** Heatmap of type I interferon response genes following APOL6 silencing. Red bar denotes the upregulated IFN type I response category. Color scale represents row-scaled normalized expression. **g,** Immunoblot of intracellular IFNβ and Actin B loading control in parental AGS cells transfected with siRNA control or APOL6-targeting siRNA. **h,** Quantification of intracellular IFNβ from g, expressed as percentage fold change relative to siRNA control (n=3 biological replicates). **i,** ELISA quantification of secreted IFNβ in culture supernatants from parental AGS cells transfected with siRNA control or APOL6-targeting siRNA (n=6 biological replicates). **j,k,** Immunoblot of intracellular IFNβ and Actin B in GFP+/control and GFP+/APOL6-overexpressing AGS cells treated with siRNA control or APOL6-targeting siRNA, and k, Quantification (n=3 biological replicates). Data are depicted as mean ±s.d. To compare control with the siRNA-1 condition, significance was determined using two-tailed, unpaired t-test with unequal variances; Data are presented as mean ± s.d.; *p ≤ 0.05, **p ≤ 0.01.

Unexpectedly, a significant enrichment of the type I interferon (IFN-I) pathway was also revealed upon *APOL6* knockdown, accompanied by marked upregulation of type I interferon-stimulated genes (ISGs), a transcriptional signature directly induced by IFN-I signaling and indicative of active pathway engagement (Fig. 3d, f). Given that IFNβ is the principal mediator of the type I interferon response, we next assessed IFNβ levels in AGS cells following *APOL6* silencing to determine whether pathway activation is affected. Immunoblot analysis demonstrated increased intracellular IFNβ protein upon knockdown (Fig. 3g–h), and ELISA quantification of conditioned supernatants confirmed a corresponding increase in secreted IFNβ (Fig. 3i), collectively indicating activation of the type I IFN response. To further confirm the specificity of this effect and phenocopy APOL6 upregulation in cancer, IFNβ levels were assessed in AGS cells stably overexpressing APOL6 subjected to siRNA control or APOL6 knockdown conditions (Fig. 3j–k). These experiments corroborated the effect of APOL6 loss in IFNβ induction, supporting a suppressive role for APOL6 in type I interferon signaling in gastric cancer cells.

### APOL6 retains KPNA3 in the nucleus to inhibit cGAS export

Given the unexpected finding of activation of the type I IFN pathway upon APOL6 silencing, we sought to determine the subcellular localization of APOL6 in AGS gastric cancer cells, as this could provide mechanistic insight into how APOL6 modulates IFNβ expression. Confocal immunofluorescence imaging of endogenous APOL6 revealed a dual localization pattern, with signal detected at the endoplasmic reticulum (ER), as confirmed by co-staining with the ER marker PDI (protein disulfide isomerase), and strikingly, also within the nucleus (Fig. 4a–f). Nuclear localization was further validated by subcellular fractionation and immunoblot analysis, which demonstrated enrichment of APOL6 in nuclear fractions of AGS cells and prominent nuclear accumulation in *APOL6*-overexpressing AGS cells (Fig. 4g–k, Suppl. Fig. 6). Collectively, these data establish APOL6 as a nuclear-resident protein in gastric cancer cells, in addition to its expected ER membrane association, indicating that nuclear localization is an intrinsic property of APOL6 that is further enhanced upon overexpression.

**Fig. 4.**
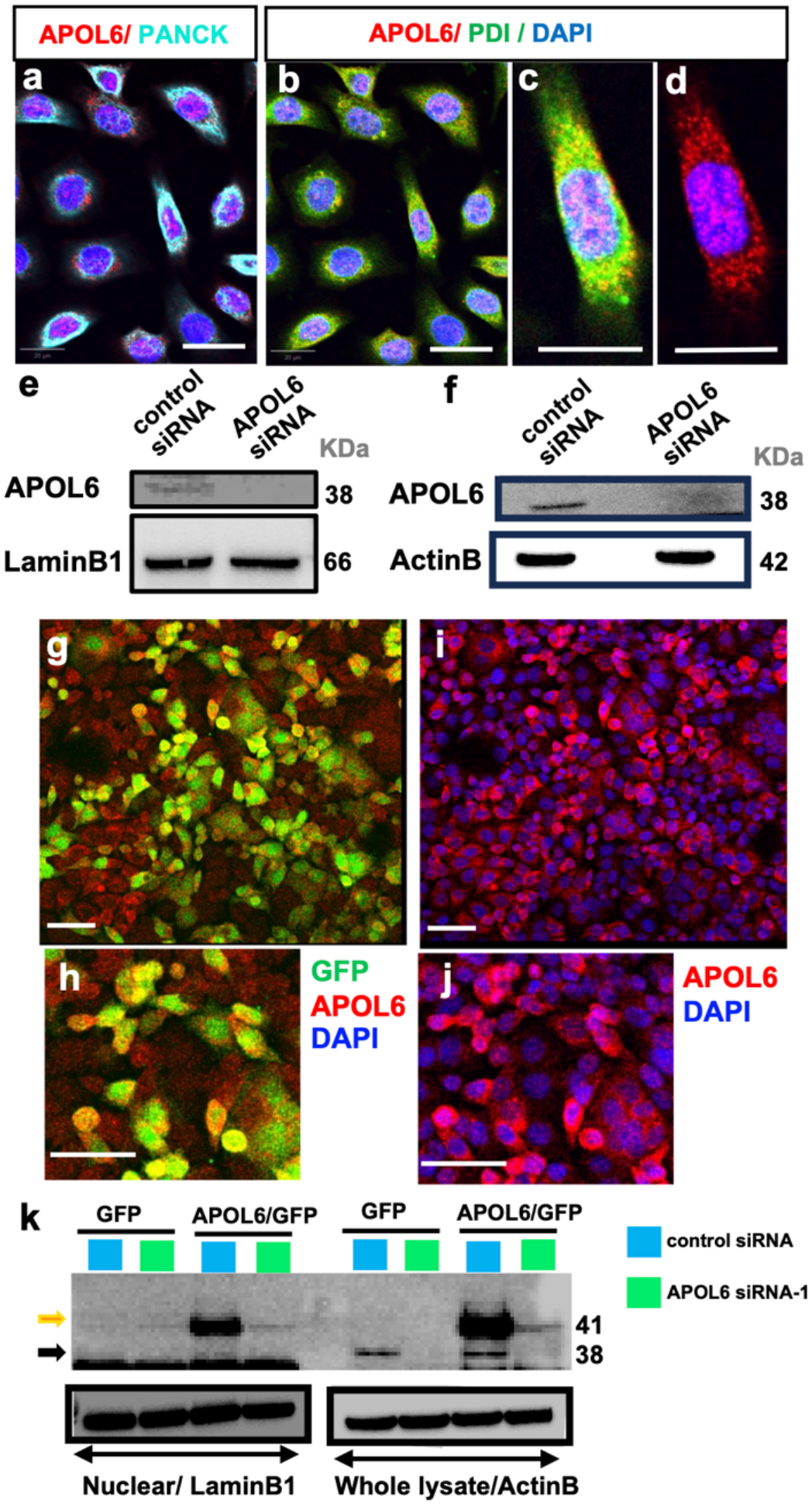
Subcellular localization of APOL6 in gastric cancer cells. **a, b,** Immunofluorescence imaging of endogenous APOL6 (red) in AGS cells by confocal microscopy. Co-staining with PanCytokeratin (PanCK, cyan) confirms epithelial identity (a). Co-staining with protein disulfide isomerase (PDI, green), a marker of the endoplasmic reticulum, and DAPI (blue) reveals partial ER association alongside a distinct nuclear localization signal (b), Scale bar: 20 µm. **c, d,** High-magnification single confocal plane images showing co-localization of APOL6 (red) with PDI (green) at the ER (c) and nuclear accumulation of APOL6 (red), with DAPI marking nuclei (blue) (d), Scale bar: 20 µm. **e,** Immunoblot of nuclear fractions from parental AGS cells transfected with control or *APOL6*-targeting siRNA, probed for APOL6. LaminB1 serves as a nuclear marker loading control. **f,** Immunoblot of whole-cell lysates from parental AGS cells transfected with control or *APOL6*-targeting siRNA, probed for APOL6. Actin B serves as a loading control. **g, h,** Representative confocal immunofluorescence overview (g) and magnified view (h) of GFP+/APOL6– overexpressing AGS cells, showing GFP (green), APOL6 (red), and DAPI (blue). Scale bar: 50 µm (g). **i, j,** Single confocal plane overview (i) and magnified view (j) of GFP+/APOL6–overexpressing AGS cells showing nuclear distribution of APOL6 (red); DAPI marks nuclei (blue). **k,** Immunoblot of nuclear extracts and whole-cell lysates from GFP+/control and GFP+/APOL6– overexpressing AGS cells, each treated with control or *APOL6*-targeting siRNA (siRNA-1). In the blot stained with APOL6 Ab, the arrows indicate the FLAG-tagged (∼41 kDa) and the endogenous (∼38 kDa) APOL6 bands, confirming nuclear enrichment of overexpressed FLAG-tagged APOL6. Lamin B1 and ActinB shown as loading controls.

The nuclear localization of APOL6 and its suppressive effect on IFNβ prompted us to investigate whether APOL6 might regulate the type I IFN pathway through modulation of cGAS, a sensor of cytosolic DNA whose nuclear exit is a known trigger of IFN-I signaling. Subcellular fractionation and immunoblot analysis revealed a significant reduction in nuclear cGAS levels upon *APOL6* silencing in parental AGS cells, an effect that was corroborated in *APOL6*-overexpressing cells upon knockdown (Fig. 5a). Consistent with these findings, confocal immunofluorescence imaging demonstrated translocation of cGAS to the nuclear periphery and redistribution of cGAS from the nucleus to the cytoplasm following *APOL6* knockdown, a phenotype we term the ‘cGAS nuclear exit phenotype’, which was quantified across both parental and *APOL6*-overexpressing cell populations (Fig. 5b–i, Suppl. Fig. 7). To assess the mechanism of cGAS nuclear export, we performed co-immunoprecipitation (co-IP) of cGAS followed by immunoblotting for CRM1 (Exportin 1), the major nuclear export receptor implicated in cGAS nuclear export ^21^. APOL6 silencing led to a significant increase in cGAS–CRM1 interaction, indicating enhanced CRM1-dependent nuclear export of cGAS upon *APOL6* loss (Fig. 5j–k).

**Fig. 5.**
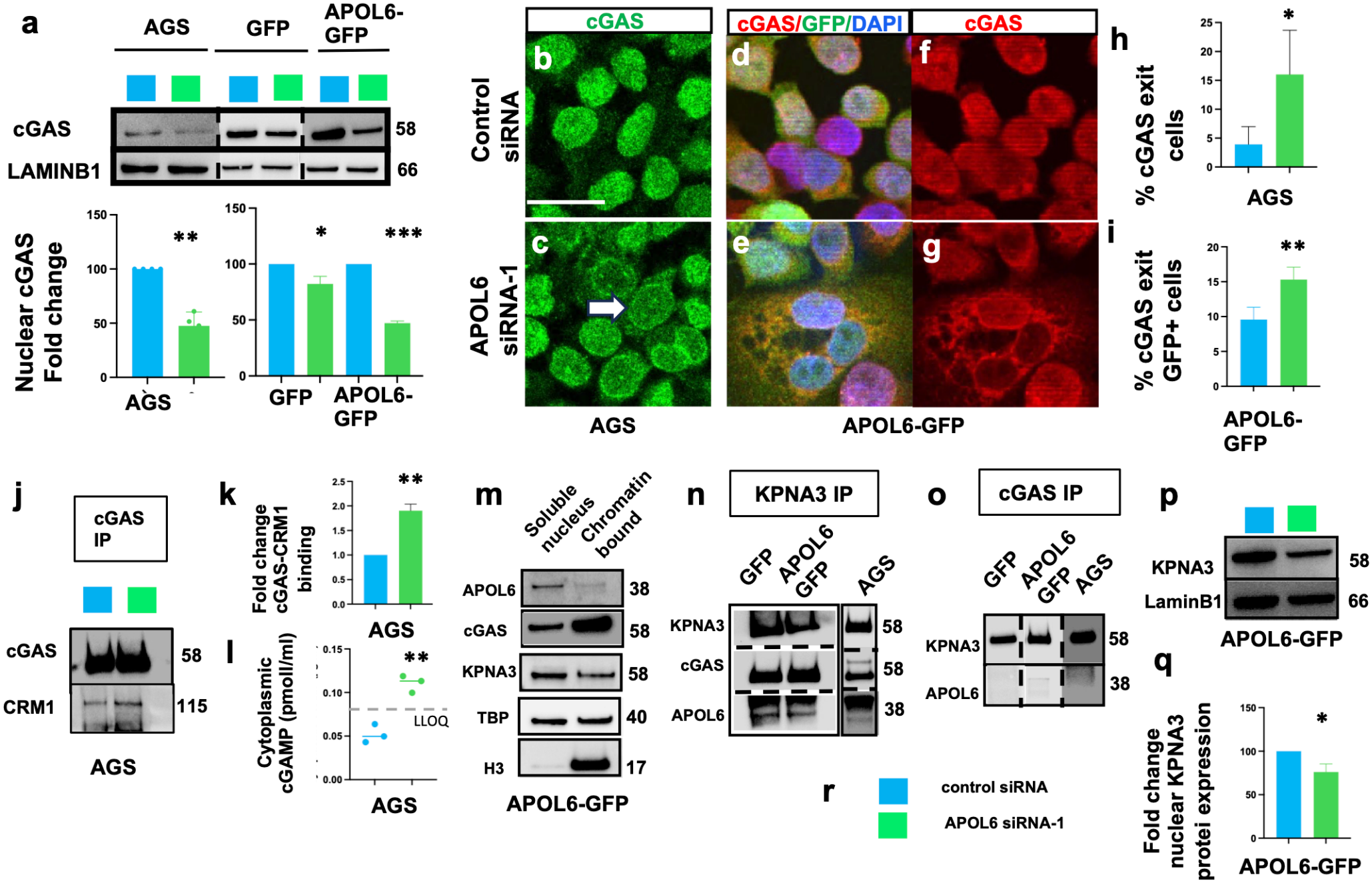
APOL6 blocks nucleocytoplasmic export of cGAS by retaining importin α in the nucleus. **a,** Immunoblot of nuclear extracts showing decreased nuclear cGAS upon APOL6 knockdown in parental (n=4 biological replicates) and GFP+/APOL6-overexpressing (n=3 biological replicates) AGS cells; lamin B1 is the loading control. Quantification shown alongside. **b–g,** Confocal immunofluorescence of cGAS localization in parental (b, c) and GFP+/APOL6-overexpressing AGS cells (d–g) before and after APOL6 silencing. White arrow indicates the cGAS nuclear exit phenotype. (b) siRNA control and (c) APOL6 knockdown in AGS cells; (d, f) siRNA control and (e, g) APOL6 knockdown in overexpressing cells; f and g show single-channel cGAS extracted from d and e respectively. Original images are provided in source data 2. **h, i,** Quantification of cells displaying the cGAS nuclear exit phenotype in control and knockdown conditions in parental (h), and GFP+/APOL6-overexpressing cells; Data represent the mean percentage of cells displaying the positive phenotype calculated across n imaging fields from 2 independent experiments for AGS cells: control, n=6, total 835 analyzed cells; siRNA-1, n=6, 1098 cells; and from one representative experiment for GFP+/APOL6-overexpressing cells: control, n=4, 1047 cells; siRNA-1, n=6, 664 cells). **j, k,** Co-IP of cGAS in nuclear extracts followed by immunoblotting for CRM1, showing increased cGAS–CRM1 interaction upon APOL6 silencing (j); quantification in (k) (n=3 biological replicates). **l,** Cytoplasmic 2’3’-cGAMP by ELISA upon APOL6 knockdown (n=3 biological replicates). Dashed line indicates lower limit of quantification LLOQ (0.082 pmol/mL); **m,** Immunoblot of soluble nuclear and histone-bound fractions probing for KPNA3, APOL6, TBP, and histone H3 in APOL6-overexpressing AGS cells. **n,** Anti-KPNA3 co-IP showing interaction of KPNA3 with cGAS and APOL6 across parental and transduced AGS cells. **o,** Anti-cGAS co-IP confirming cGAS–KPNA3 interaction and absence of direct cGAS–APOL6 binding. **p, q,** Immunoblot of nuclear KPNA3 in GFP+/APOL6-overexpressing cells upon APOL6 knockdown (p); quantification (n=3 biological replicates) in (q). **r,** Colour key: blue, control siRNA; green, APOL6 siRNA-1. To compare control with the siRNA-1 condition, significance was determined using two-tailed, unpaired t-test with unequal variances; Data are presented as mean ± s.d.; *p ≤ 0.05, **p ≤ 0.01, ***p ≤ 0.001.

We next examined cGAMP (cyclic guanosine monophosphate-adenosine monophosphate – cyclic GMP-AMP) levels in cytoplasmic extracts by ELISA to quantify cGAS enzymatic activity, as cGAMP is the second messenger produced when cGAS binds cytosolic DNA, and its generation is the key upstream step that drives IFN-I induction ^22^. Consistent with increased nuclear export of cGAS, quantification demonstrated a significant elevation of cytoplasmic cGAMP levels upon *APOL6* silencing in parental AGS cells (Fig. 5l), linking nuclear exit of cGAS to downstream activation of the cGAS–cGAMP signaling axis, further supported by the observed increase in IFNβ expression and secretion upon *APOL6* silencing.

To elucidate the molecular mechanism by which nuclear APOL6 retains cGAS, we examined its association with importin α (KPNA3), a nuclear transport adaptor previously identified as an APOL6 interactor ^23^. To confirm the subcellular context of this interaction, we performed fractionation of APOL6-overexpressing AGS cells into soluble nuclear and histone-bound fractions. Immunoblot analysis demonstrated that KPNA3 and APOL6 were predominantly detected in the soluble nuclear fraction, with no signal in the histone-bound fraction for APOL6 (Fig. 5m). Notably, while cGAS was present in the soluble nuclear fraction, a proportion was detected in the histone-bound fraction, in agreement with the well-characterized association of cGAS with chromatin ^8,9^. Importin α canonically facilitates the nuclear import of NLS-bearing cargo and has been shown to interact with cGAS ^24^.

Given the established interaction between APOL6 and KPNA3, we investigated the hypothesis that APOL6 may retain cGAS in the nucleus through a shared KPNA3 interaction. Co-IP experiments using an anti-KPNA3 antibody confirmed the formation of a complex through interactions of KPNA3 with cGAS and APOL6 across parental, GFP control and *APOL6*-overexpressing AGS cells (Fig. 5n). Critically, reciprocal co-IP using an anti-cGAS antibody confirmed that although cGAS interacts with KPNA3, it does not directly bind APOL6 (Fig. 5o), suggesting that APOL6 retains cGAS in the nucleus indirectly, through its interaction with KPNA3 rather than through direct binding. Consistent with this model, *APOL6* silencing in APOL6-overexpressing cells also triggered nuclear exit of KPNA3 itself, as demonstrated by immunoblot analysis of nuclear fractions and quantification thereof (Fig. 5p–q).

Studies have shown that upon nuclear entry of the importin/cargo complex, a fraction of importin-α escapes Nuclear Pore Complex (NPC)-proximal recycling and accumulates in the nucleoplasm ^25,26^. We propose that this nucleoplasmic pool of KPNA3 captures nuclear cGAS and that APOL6 stabilizes the resulting complex, preventing its export. Consistent with this model, APOL6, KPNA3, and cGAS co-reside in the soluble nuclear fraction, supporting their retention within the nucleoplasm. Taken together, our findings reveal a mechanism in which nuclear APOL6 retains KPNA3 in the nucleoplasm, thereby preventing CRM1-dependent cGAS nuclear export and suppressing downstream cytoplasmic cGAMP production and type I IFN pathway activation.

### APOL6 silencing in tumor cells enhances immune sensitivity

Type I interferons and their downstream interferon-stimulated genes (ISGs) are central regulators of innate and adaptive immune cell recruitment and activation; their suppression within the tumor microenvironment constitutes a recognized mechanism of immune evasion across cancer types ^27^. Having established that nuclear APOL6 sequesters KPNA3 to block CRM1-dependent cGAS nuclear export and dampen type I IFN pathway activation, we next asked whether this suppression carries functional consequences for anti-tumor immunity.

Analysis of the TCGA immune atlas ^28^ shows that amplifications and deletions of *APOL6* are significantly associated with multiple aspects of the tumor microenvironment, including leucocyte fraction (Amp p=10^−4^, Del p=10^−13^), lymphocyte infiltration (Del p=10^−8^), and abundance of different immune cell types such as CD8 T cells (Amp p=10^−6^, Del p=10^−5^), CD4 T cells (Amp p=10^−6^), macrophages (Amp p=10^−7^, Del p=10^−4^), mast cells (Amp p=10^−7^), activated NK cells (Amp p=10^−5^), and resting NK cells (Del p=10^−5^), corroborating on the immunomodulatory properties for APOL6.

T cells, particularly cytotoxic CD8⁺ T lymphocytes, are the primary effectors of tumor cell elimination, and their activity is critically shaped by the immunological state of the tumor cell itself. Suppression of IFN-I signaling within tumor cells is an established mechanism of immune evasion, limiting T cell recruitment, recognition, and effector function. To determine whether *APOL6* loss is sufficient to enhance T cell-mediated cytotoxicity, we set up a co-culture experimental system.

Given that APOL6 shares only ∼40% homology with its murine orthologue (Suppl. Fig. 8), we employed a strictly human model to interrogate these functional consequences. Primary human T lymphocytes were isolated from peripheral blood mononuclear cells (PBMCs) of two independent healthy donors, to assess for donor-specific batch effects, and co-cultured with AGS gastric cancer cells in which *APOL6* was silenced using two independent siRNAs.

We employed two complementary co-culture systems (Fig. 6a). In the first, CD8 T cells were pre-activated with anti-CD3/CD28 beads prior to co-culture, providing a standardized activation state that isolates tumor cell-intrinsic effects on T cell killing capacity. In the second, naïve CD8 T cells were co-cultured directly with AGS cells, modelling de novo immune engagement. This system additionally preserves native membrane organization, enabling unbiased surface protein spatial profiling by Pixelgen’s Proximity Network Assay (PNA), a nanoscale, imaging-free technology that maps the spatial organization and interactions of surface proteins on single cells using Next-Generation Sequencing (NGS)^29–31^.

**Fig. 6.**
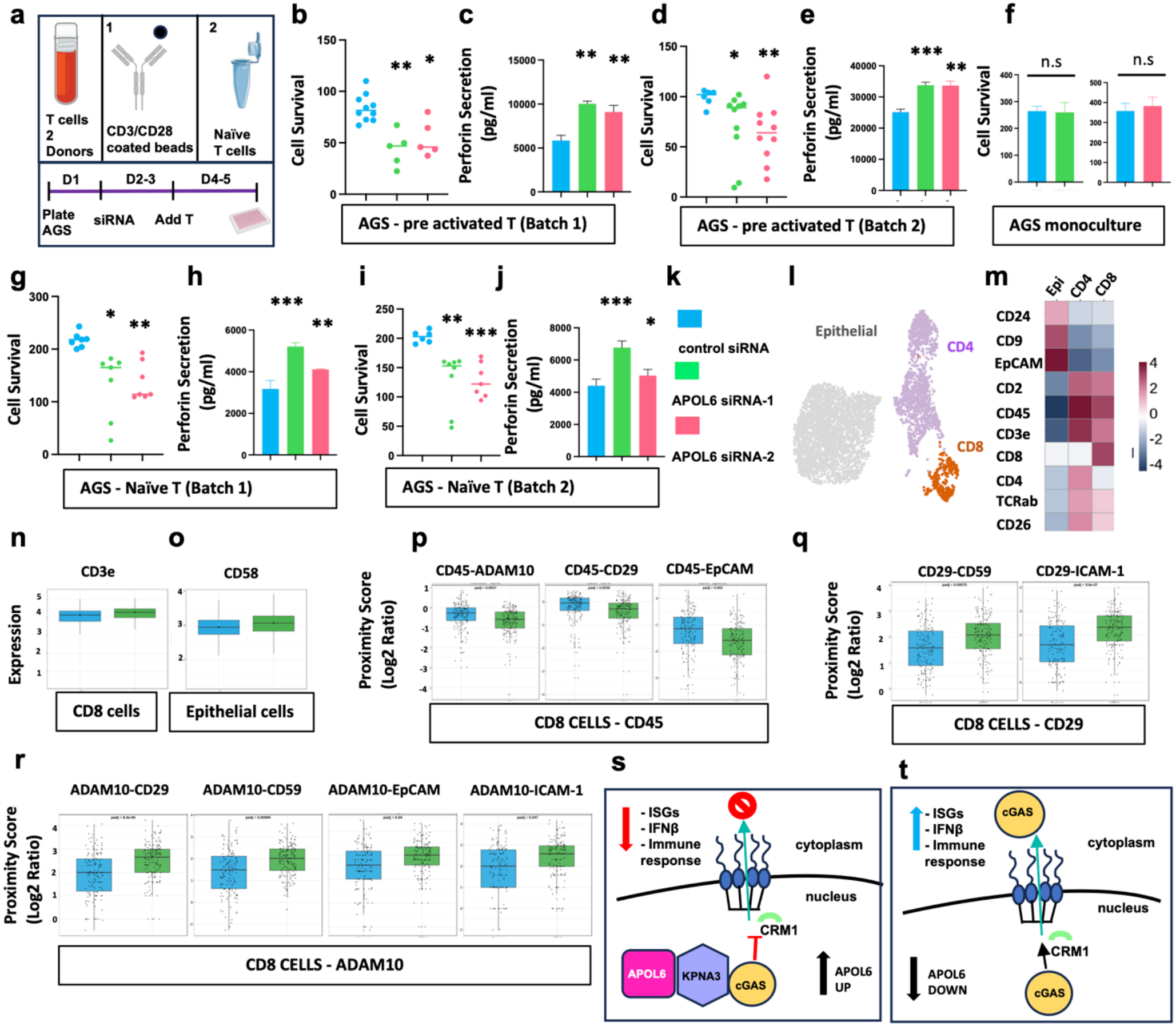
*APOL6* loss in gastric cancer cells sensitizes cytotoxic responses of T lymphocytes in co-culture. **a**, Co-culture protocol. T cells from healthy donors (batches 1 and 2) were activated with anti-CD3/CD28 beads or used at naive state; T cells co-cultured with siRNA-transfected AGS cells for 48h. **b–e**, Reduced survival (b, d) and increased perforin secretion (c, e) in APOL6-silenced AGS cells, co-cultured with activated T cells from batches 1 (b, c) and 2 (d, e). Survival; batch1: n=10 (control), n=5 (siRNA-1), n=5 (siRNA-2); batch2: n=6 (control), n=10 (siRNA-1), n=10 (siRNA-2); Perforin; n=3 (control, siRNA-1, siRNA-2). **f**, siRNA-1 and siRNA-2 transfection does not affect AGS survival in monoculture (48h); n=3 biological replicates. **g–j**, Reduced survival (g, i) and increased perforin secretion (h, j) in APOL6-silenced AGS cells, co-cultured with naive T cells from batches 1 (g, h) and 2 (i, j); Survival; batch1: n=7 (control, siRNA-1, siRNA-2), batch2: n=6 (control), n=8 (siRNA-1), n=7 (siRNA-2); Perforin: n=5 (control, siRNA-1, siRNA-2). Regarding co-culture data, in graphs depicting survival, data points (n) represent co-culture replicates (wells) from each independent experiment per T-cell batch and activation condition. In graphs depicting perforin concentration, n represents technical replicates of supernatants corresponding to each independent experiment per T-cell batch and activation condition. **k**, Colour key for panels b–j. **l**, UMAP of MPX spatial proteomics (naive T cell–AGS co-cultures), identifying CD4, CD8 T cell, and epithelial clusters. **m**, Heatmap of surface markers confirming cluster identity. **n, o**, Violin plots of CD3e expression on CD8 T cells (n) and CD58 on epithelial cells (o). APOL6 loss in AGS cells increases CD3e (padj = 0.002) and CD58 (padj = 3.08 x 10-16). **p-r,** Proximity score on CD8 T cells co-cultured with APOL6-silenced AGS cells, showing decreased proximity of CD45 with ADAM10 (padj = 0.0037), with CD29 (padj = 0.0036), or EpCAM (padj = 0.002) (p), and increased co-localization of CD29 with CD59 (padj = 0.00075) and ICAM-1 (padj = 9.6 x 10-7) (q), and of ADAM10 with CD29 (padj = 8.4 x 10-6), CD59 (padj = 0.00084), EpCAM (padj = 0.04), and ICAM-1 (padj = 0.047) (r). **s, t,** Proposed mechanism. APOL6 sequesters cGAS through KPNA3, blocking CRM1-dependent cGAS export and attenuating IFN-I signaling. APOL6 loss (t) releases cGAS to the cytoplasm, activating the cGAS-IFN-I axis and enhancing T cell cytotoxicity. To compare control with each siRNA condition, statistical analysis was performed using two-tailed Welch’s t-test with Holm’s multiple-comparison adjustment. Data are presented as mean ± s.d.; *p ≤ 0.05, **p ≤ 0.01, ***p ≤ 0.001;; n.s. not significant.

Across both donor batches and co-culture systems, *APOL6* loss in AGS cells resulted in significantly increased T cell-mediated killing (Fig. 6b, d, g, i), and elevated perforin levels (Fig. 6c, e, h, j), relative to siRNA control conditions, corroborating enhanced cytotoxic T lymphocyte activity upon *APOL6* loss. This enhanced cytotoxic response was robust across T cell activation states, indicating it is driven by tumor cell-intrinsic reprogramming rather than a specific co-stimulatory context. Critically, siRNA transfection alone had no effect on AGS cell viability in the absence of T cells, confirming that the observed reduction in tumor cell survival was attributable to T cell-mediated killing rather than siRNA cytotoxicity (Fig. 6f, Suppl Fig. 9). In additional co-culture experiment using donor T cells partially HLA-compatible to the AGS cells (matched at HLA-A, HLA-C and DRB1), APOL6 knockdown similarly increased T-cell-mediated cytotoxicity, supporting the relevance of APOL6-mediated immune sensitization in the context of HLA-compatible tumor–T cell interactions (Suppl. Fig. 10).

Proximity Network Assay (PNA) is a DNA-based method for constructing three-dimensional nanoscale maps of 155 proteins in single cells. PNA employs barcoded antibodies and *in situ* rolling circle amplification to generate >40,000 spatial nodes per cell, which are linked through proximity-dependent gap-fill ligation and decoded by DNA sequencing, forming single cell Proximity Networks, capturing single-cell protein abundance and protein colocalization events reflecting cell membrane protein interactions^29,30^. Analysis of surface protein abundance in AGS cells revealed upregulation of CD58 (Fig. 6o), a GPI-anchored protein, which may reflect alterations in membrane organization following *APOL6* loss. Increased CD58 expression is expected to enhance CD2-mediated co-stimulation of CD8 T cells, an established adhesion and co-stimulatory axis that contributes to stabilization of T cell–target cell interactions and lowers the threshold for T cell activation ^32–35^.

Using Pixelgen’s single-cell membrane spatial profiling and immune-based panel we further interrogated the membrane-level mechanisms underlying cytotoxicity of co-cultured T cells. Unsupervised clustering identified apart from an epithelial cell cluster ^36–39^, also two distinct populations corresponding to CD4 and CD8 T cells (Fig. 6l-m), each displaying characteristic membrane organization patterns in the *APOL6* loss condition, consistent with divergent responses to tumor cell-intrinsic reprogramming (Suppl. Fig 11). Given the central role of CD8 T cells as the primary mediators of direct tumor cell killing, spatial analysis and interpretation focused on the CD8 compartment. CD8 T cells in the *APOL6* loss condition showed increased surface CD3ε expression, indicating modulation of TCR complex signaling capacity (Fig. 6n). These co-cultured CD8 T cells exhibited a clear pattern of spatial reorganization of membrane proteins, suggestive of an enhanced cell–cell interaction (Fig. 6 and Suppl Fig.9). Specifically, we detected enhanced clustering of molecules characteristic of active synapse engagement: CD29 (β1 integrin), which is associated with activated and cytotoxic CD8 T cell states ^40,41^, together with ICAM, a key adhesion molecule that stabilizes T cell interactions, and ADAM10 (Fig. 6q-r), a sheddase known to be recruited and activated at the immune synapse ^42–44^.

This pattern indicates the formation of an organized adhesion and membrane remodeling interface consistent with synapse-like architecture at the T cell–tumor cell contact site. Notably, ADAM10 showed increased co-localization with ICAM1, CD59, and EpCAM (Fig. 6r). The presence of EpCAM signal, a tumor-associated marker ^45^, within the T cell compartment supports the notion that these domains correspond to sites of direct T cell–tumor cell contact, rather than T cell-intrinsic expression. Importantly, CD45 exhibited reduced co-localization with CD29, ADAM10, and EpCAM (Fig. 6p), consistent with the well-established exclusion of CD45 from close-contact zones during immune synapse formation, a process that facilitates productive TCR signaling by limiting access of this large phosphatase to the signaling interface ^46–49^. Collectively, these findings indicate that loss of *APOL6* in AGS cells drives remodeling of tumor cell–T cell interactions, resulting in enhanced adhesion, coordinated membrane reorganization, permissive to productive cytotoxic CD8 T cell engagement, consistent with the IFN-driven reprogramming observed in AGS cells.

Integrating the mechanistic data presented in this study, we propose a model in which nuclear APOL6 sequesters KPNA3 within the nucleus, thereby blocking CRM1-dependent cGAS nuclear export, attenuating IFN-I pathway activation, reducing IFNβ production and ISG expression, and ultimately limiting T cell effector-mediated anti-tumor cytotoxicity (Fig. 6s-t).

## DISCUSSION

Here we identify APOL6, a metabolic protein with established roles in lipid homeostasis, as a tumor cell-intrinsic suppressor of immune responses in gastric cancer. Using an integrative approach spanning transcriptomics, cell biology, functional immunology, and spatially resolved surface proteomics, we delineate a previously undescribed mechanism whereby nuclear APOL6 sequesters importin α (KPNA3) within the nucleus, blocking CRM1-dependent cGAS nuclear export, attenuating type I interferon pathway signaling, and ultimately constraining cytotoxic T cell-mediated tumor killing. These findings position APOL6 at the intersection of nuclear cGAS biology, IFN-I responses, and lipid metabolism, a convergence with implications for immune evasion and therapeutic targeting in one of the most immunosuppressive solid tumor contexts.

Defining the regulators of cGAS nucleocytoplasmic exit is not only relevant to tumor immunity but to the broader understanding of how this ancient sensor operates in the nuclear compartment. Our data identify APOL6 as a previously unrecognized regulator of nucleoplasmic cGAS export. We propose a model where the KPNA3/cGAS/APOL6 complex is retained in the nucleoplasm away from the NPC, therefore lacking access to the machinery required for importin-a dependent resolution^25,26^, while anchoring to APOL6 drives its formation and persistence. To our knowledge, this is the first description of a tumor cell-intrinsic metabolic protein acting as a gatekeeper of cGAS nuclear export, defining a new regulatory node in the cGAS–IFN-I axis in cancer. Consistent with this model, transcriptomic analysis of TCGA STAD data reveals a significant positive correlation between APOL6 and cGAS expression in gastric tumors (Suppl. Fig. 12), suggesting that APOL6-high tumors accumulate rather than lose cGAS, pointing to active suppression of an intact sensing pathway.

The relevance of cGAS nucleocytoplasmic shuttling as an immune regulatory mechanism is likely particularly pertinent to tumor cells relative to other TME compartments. Consistent with this, recent work identified MSH6 as a tumor cell-intrinsic negative regulator of cGAS-mediated immunity that facilitates cGAS nuclear import by enhancing its interaction with another importin-α member protein, namely KPNA2^50^. MSH6’s dual role as a DNA mismatch repair factor corroborates similar findings that genomic instability and cGAS regulation are functionally linked^51^, while interestingly suggests also that multiple oncogenic contexts converge on importin-α-mediated cGAS localization as a novel immune evasion strategy. In contrast to MSH6, which operates on the import side of cGAS trafficking, APOL6 defines a distinct mechanism of nuclear export inhibition, together illustrating that importin-α-dependent regulation represents a broader node in tumor immune evasion^50^.

Genomic instability, aneuploidy, and the accumulation of cytoplasmic chromatin fragments are intrinsic hallmarks of malignant transformation and constitute endogenous sources of cytosolic DNA that can directly stimulate cGAS nuclear export and downstream IFN-I activation ^52–54^. Consistent with this, single-cell transcriptomic analysis reveals that APOL6 upregulation is largely restricted to malignant gastric epithelial cells, suggesting that APOL6-mediated inhibition of cGAS nuclear export represents a cell-autonomous adaptation that operates preferentially within the tumor cell compartment. APOL6 expression is unlikely to be uniform across tumor stages or cell populations, and patient-derived spatial transcriptomic studies stratified by APOL6 expression will be needed to map the full intratumoral heterogeneity of this immune evasion mechanism. Moreover, capturing the architectural complexity of the human gastric TME will offer insight on how APOL6-mediated immune suppression shapes immune cell infiltration and tumor control across disease stages at the tissue level.

The functional consequences of APOL6-mediated suppressive mechanism can be substantial. Type I interferons are pleiotropic orchestrators of anti-tumor immunity, driving CD8⁺ cytotoxic T lymphocyte activation, NK cell effector function, and dendritic cell maturation, while restraining immunosuppressive populations including regulatory T cells and M2-polarised tumor-associated macrophages ^55–63^. *APOL6* loss restored IFNβ production and induced a program of interferon-stimulated genes in AGS cells, translating directly into enhanced CD8⁺ T cell-mediated cytotoxicity and elevated perforin release. Given that APOL6 shares only ∼40% sequence homology with its murine orthologue, we employed a strictly human co-culture framework, allowing the functional consequences of *APOL6* loss to be interrogated in the biological and clinical context in which this mechanism is most relevant. The effect was robust across both bead-activated and naïve co-culture systems and was further observed using a partially HLA-compatible donor, arguing that the enhanced killing reflects tumor cell-intrinsic reprogramming rather than being dependent on T cell activation state or allogeneic responses. Spatial membrane proteomics further revealed that APOL6 loss qualitatively remodels immune synapse architecture ^64,65^.

CD8⁺ T cells co-cultured with *APOL6*-silenced AGS cells exhibited enhanced surface CD3ε expression, increased clustering of CD29, ICAM1, and ADAM10, and the characteristic exclusion of CD45 from close-contact zones required for productive TCR signaling ^40,42,44,48^. Together, these data indicate that APOL6-mediated immune suppression operates through IFN-I attenuation that is mechanistically coupled to the remodeling of the physical interface between tumor and immune cells, collectively suppressing the assembly of a productive cytotoxic synapse. That APOL6 loss is sufficient to restore both the molecular and spatial prerequisites for effective CD8⁺ T cell killing underscores that this single tumor cell-intrinsic node exerts coordinated control over immune engagement.

The immunological consequences of type I IFN signaling in cancer are profoundly context dependent. While acute IFN-I responses broadly support immune effector function, chronic or constitutively elevated signaling can paradoxically promote T cell exhaustion and checkpoint blockade resistance ^66^. The IFN-I induction we observe upon *APOL6* silencing reflects derepression of an actively suppressed pathway rather than further engagement of a chronically active one, a mechanistic distinction that may bear on the immunological outcome of therapeutic APOL6 targeting, though this will require direct evaluation in appropriate preclinical and clinical contexts.

A central conceptual contribution of this work is the identification of APOL6 as a molecular bridge between the metabolic identity of the tumor cell and its immunological behavior. APOL6 upregulation in gastric tumor epithelia is consistent with the broader metabolic reprogramming of malignant transformation, in particular, the shift toward anabolic lipid synthesis and altered cholesterol homeostasis that supports rapid proliferation and membrane biogenesis ^67^. Our transcriptomic data reveal that APOL6 silencing alters this metabolic state, inducing fatty acid oxidation and suppressing cholesterol biosynthesis, a shift that may itself contribute to immune synapse remodeling, given the well-established sensitivity of membrane organization to local cholesterol abundance ^68^. What is mechanistically striking is that a protein co-opted by the tumor cell to sustain lipid metabolic programs simultaneously operates in the nucleus to gate innate immune sensing. This dual functionality, rewiring metabolism while enforcing immune invisibility, positions APOL6 as a potentially significant therapeutic target.

Taken together, this work establishes APOL6 as a previously uncharacterized gatekeeper of nuclear cGAS retention and type I interferon signaling, coupling the metabolic identity of the tumor cell to its immunological behavior through a novel importin α-dependent nuclear mechanism, and opening avenues for therapeutic intervention in cancer.

## ACKNOWLEDGEMENTS.

We acknowledge support from the NCI (R01CA258776) to ISV, the Ludwig Center at Harvard and the NCI Outstanding Investigator Award R35CA232105 to FJS. We thank Harvard Cancer Consortium in Boston, MA, for the use of the Spatial Technologies Unit (RRID:SCR_024905), which performed the multiplexed immunoprofiling and molecular pixelation assays. Harvard Cancer Consortium is supported in part by an NCI Cancer Center Support Grant # NIH 5 P30 CA06516. Data analysis was performed on the Ithaka High-Performance Computing system of the Spatial Technologies Unit and the O2 HPC of Harvard Medical School.

## Competing Interests

I.S.V., F.J.S., and K.P. are inventors on a patent related to the discovery described in this work.

I.S.V. consults for Guidepoint Global, (Aldat) Chronicle Medical Software Inc., Jefferies, AlphaSights, and Mosaic outside of the submitted work.

D.A consults Chugai, Pfizer SAB, Pfizer research support

The remaining authors declare no competing interests

## Author Contributions

I.S.V., F.J.S., and K.P. conceived and designed the study. K.P. designed and performed all in vitro experiments, collected and analyzed data, and coordinated downstream computational and image analyses. Y.M. performed bulk RNA-sequencing and single-cell sequencing bioinformatic analyses. S.U.N. analyzed the Molecular Pixelation data and multiplex-staining images. A.P. performed multiplex staining and image acquisition. N.K. processed the multiplex-staining images. G.C. assisted with the co-culture experiments. M.V. examined multiplex staining and provided pathological assessment of gastric cancer tissue. D.A. provided domain expertise. I.S.V., F.J.S., and K.P. wrote the manuscript, with input from all authors. I.S.V. and F.J.S. provided oversight of the study.

## Data Availability

Raw RNA sequencing data generated in this study will be available at NCBI Gene Expression Omnibus. Publicly available datasets re-analyzed comprise single-cell RNA sequencing (scRNA-seq) data of gastric cancer patient tissues included in Sun et al. (Nat. Comm., 2022) and obtained by Open Archive for Miscellaneous Data (OMIX) database. The multiplex staining images supporting study findings have been deposited at the BioImage Archive (EMBL-EBI).

## Code Availability

Computational analyses are described in detail in the methods section. Code utilized will ne available at https://github.com

## MATERIALS AND METHODS

### Cell culture

The gastric cancer cell line AGS (ATCC CRL-1739) was maintained in RPMI-1640 medium (Gibco, Gaithersburg, MD, USA) supplemented with 10% fetal bovine serum (FBS; Invitrogen, Carlsbad, CA, USA). Cells were cultured at 37°C in a humidified atmosphere containing 5% CO₂. AGS cells were selected as a suitable in vitro model for studies of cGAS nucleocytoplasmic trafficking on the basis of exhibiting homogeneous nuclear cGAS expression.

### Lentiviral transduction and stable overexpression

For stable overexpression of APOL6, lentiviral particles were produced by VectorBuilder encoding either a GFP-FLAG-tagged APOL6 construct (pLV[Exp]-Puro-EF1A>FLAG/3xGGGGS/hAPOL6:P2A:EGFP) or a GFP-FLAG empty vector control (pLV[Exp]-Puro-EF1A>FLAG/3xGGGGS:P2A:EGFP). AGS cells were transduced with the lentiviral particles and stable integrants were selected and maintained in complete medium supplemented with puromycin (1 µg/ml). In the empty vector control, the minimal upstream sequence reduces P2A cleavage efficiency, yielding a FLAG-GFP fusion protein that remains cytoplasmic and is absent from nuclear fractions (Supplementary Figure 6). In GFP-FLAG-tagged APOL6 transduced cells, overexpression was detected by anti-APOL6 antibody on western blot, distinguishing the FLAG-tagged APOL6 construct by its higher molecular weight relative to endogenous protein, while confirming P2A-mediated cleavage of EGFP from FLAG-APOL6, ensuring the EGFP moiety did not interfere with APOL6 localization or function (Figure 4k).

### siRNA transfection

AGS cells were transfected with small interfering RNAs (siRNAs) at a final concentration of 30 nM using TransIT-X2 transfection reagent (Mirus Bio, Madison, WI, USA) according to the manufacturer’s protocol. Predesigned siRNAs targeting *APOL6* and a non-targeting negative control siRNA were purchased from Millipore Sigma. A second control siRNA was evaluated, and two independent siRNA sequences targeting *APOL6* were used to control for off-target effects.

### RNA extraction and RT-qPCR

Total RNA was extracted using the RNeasy Mini Kit (Qiagen, Hilden, Germany). Reverse transcription was performed on 2 µg of total RNA using the SuperScript IV Reverse Transcriptase kit (Thermo Fisher Scientific, Waltham, MA, USA) with a combination of oligo(dT) and random hexamer primers. Quantitative PCR (qPCR) was performed on 1:5-diluted cDNA using the LightCycler 480 SYBR Green I Master Mix (Roche, Basel, Switzerland) according to the manufacturer’s protocol. For end-point RT-PCR, diluted cDNA was amplified for 34 cycles using Phusion High-Fidelity Polymerase (New England Biolabs, Ipswich, MA, USA). All primers were purchased from Integrated DNA Technologies (IDT). *GAPDH* was used as a housekeeping reference gene for normalization. The following primer sequences were used (5’-3’):_APOL6_Forward_(AGAAAGTGAGGCTGGTGTTG),_APOL6_reverse_(CAGATCTCCGTCTTGTAGCTC);_GAPDH_forward_(ACATCGCTCAGACACCATG),_GAPDH_reverse_(TGTAGTTGAGGTCAATGAAGGG).

### RNA sequencing

Total RNA was extracted as described above. For RNA sequencing, triplicates of AGS cells subjected to APOL6 silencing with two independent siRNAs, alongside a non-targeting siRNA control (nine samples in total), were prepared for strand-specific, paired-end RNA sequencing (2×150 bp; Illumina) with polyA selection and a target depth of 30 million reads per sample.

### Bioinformatic analysis

Raw sequencing reads underwent quality control via MultiQC v1.5^69^, were trimmed using Cutadapt v2.5 ^70^. Transcript-level abundances were quantified directly from the trimmed reads using Salmon v1.2.1^71^ against a decoy-aware index built from the GENCODE release 32 transcriptome with the GRCh38.p13 primary assembly as decoy sequence. Transcript-level estimates were summarized to gene level using tximport^72^with the GENCODE v32 primary assembly annotation. Differential expression analysis was conducted using DESeq2 v1.42.1^73^ with significance defined as a false discovery rate (FDR) < 0.05, and pathway enrichment analysis was performed by clusterProfiler^74^ with all MSigDB pathway collections^75^. Heatmaps were generated using the pheatmap^76^ R package. Principal Component Analysis (PCA) was conducted using the prcomp function in R^77^, and the results were visualized using the ggplot2 package v3.5.1^78^. Raw sequencing data have been deposited in the Gene Expression Omnibus (GEO).

### Single-cell RNA sequencing analysis of gastric cancer patient data

Publicly available single-cell RNA sequencing (scRNA-seq) data from Sun et al. (Nature Communications, 2022^20^, Open Archive for Miscellaneous Data (OMIX) database were used to examine *APOL6* expression across tumor and normal gastric epithelial cell populations. Briefly, the dataset comprised 166,533 single cells from 10 gastric cancer (GC) patients (GC01–GC10). The cell annotations and cell embeddings were provided by the original authors. Epithelial cells were extracted, and tumor and normal cells were distinguished by the provided annotations. The resulting epithelial cell populations included normal clusters, tumor clusters, intestinal metaplasia (IM) clusters, an uncertain cluster, and goblet cells. Normal clusters comprised cells from multiple patients, whereas tumor clusters were assigned to individual patients (GC07, GC08-1, GC08-2 and GC10). Data normalization and scaling were conducted using SCTransform in the R package Seurat v4^79^, and bar plots were generated using the R package ggplot2^78^.

### Multiplex immunofluorescence staining, imaging and analysis

APOL6 protein expression was assessed by multiplex immunofluorescence on tumor microarrays (TMAs) comprising 48 cores from healthy stomach tissue and gastric adenocarcinoma specimens representing a range of disease subtypes and stages. Staining was performed at the Spatial Technologies Unit using the PhenoCycler-Fusion platform (Akoya Biosciences, Menlo Park, CA, USA) and imaged by the integrated microscope. The multiplex panel comprised antibodies for targets examined: PanCytokeratin (PanCK, epithelial cells), Decorin (DCN, fibroblasts), alpha-smooth muscle actin (αSMA), CD31/PECAM1 (endothelium), CD3 (T cells), CD8 (cytotoxic T cells), CD163 (myeloid cells), Ki67 (proliferation marker). Exposure for all channels was set to 150 ms default with automatic saturation adjustment to optimize exposure and signal-to-noise ratio. The multiplex panel antibodies, imaging cycles, antibody–reporter pairings, and catalogue identifiers are detailed in Supplementary Table 3.

Following imaging, antibodies and reporters were stripped, and an anti-APOL6 antibody (goat, Thermo Fisher Scientific, PA5-18979; 1:150 dilution) was applied as an additional immunohistochemical stain. Antibody dilution was determined by immunofluorescent staining on normal human tonsil slides (Fisher Scientific, 22-457-427). Sections were imaged using the PhenoImager HT whole-slide scanner at 40× magnification and pre-processed using InForm Advanced Image Analysis Software (version 2.3; PerkinElmer, Waltham, MA, USA). Haematoxylin and eosin (H&E) staining of the same tissue section was also available. For APOL6 expression analysis across cell types, images of DAPI staining were spatially registered using QuPath, leveraging rigid and non-linear registration to align corresponding structures.

Multiplexed tissue images were imported into QuPath (v0.5.1) and nuclear segmentation was performed using the Mesmer deep learning model implemented in the DeepCell framework. Mesmer was run in nuclear segmentation mode using the DAPI at an image resolution of 0.5 µm/pixel. Nuclear masks were expanded by a maximum distance of 10 pixels to generate cell boundaries while preventing overlap between neighboring cells. Channel display ranges were set using automated min/max thresholding for all markers; for APOL6, the minimum and maximum intensity thresholds were manually defined as 34 and 100, respectively. Marker expression intensities were quantified for both nuclear and cytoplasmic compartments using QuPath. Per-cell intensity measurements were imported into Seurat (v5). Individual samples were converted into Seurat objects using quantified marker intensities as the expression matrix. Quality control filtering was performed independently for each sample. Cells with absent or low DAPI signal were excluded, and marker-specific filtering thresholds were applied to remove low-quality cells. Following this, we performed centered log-ratio (CLR) normalization across cells, followed by feature scaling and principal component analysis (PCA). Batch effects were corrected in the PCA space using Harmony v1.2.3, with samples specified as batches. Graph-based clustering using the Louvain algorithm was performed using the first 9 principal components and with a resolution parameter of 0.3. Differential marker analysis identified cluster-specific marker proteins, enabling manual annotation of major cell types.

### Western blotting

For whole-cell lysates, cells were pelleted by centrifugation at 300 × g for 5 minutes at room temperature, washed with ice-cold PBS, and lysed in RIPA buffer supplemented with Protease and Phosphatase Inhibitor Cocktail (Thermo Fisher Scientific). Lysates were incubated on ice for 15 minutes and clarified by centrifugation at 13,000 × g for 5 minutes at 4°C. Nuclear and cytoplasmic fractions were isolated using the NE-PER Nuclear and Cytoplasmic Extraction Reagents (Thermo Fisher Scientific) according to the manufacturer’s protocol. Nuclear soluble and chromatin-bound protein extracts were prepared using the Subcellular Protein Fractionation Kit for Cultured cells (Thermo Fisher Scientific) according to the manufacturer’s protocol. Protein concentration was determined using the Pierce BCA Protein Assay Kit (Thermo Fisher Scientific). Equal amounts of protein (20-30 µg) were resolved by SDS-PAGE and transferred to membranes for immunoblotting, and ECL SuperSignal™ West Pico PLUS Chemiluminescent Substrate (ThermoFisher) was used for detection. PageRuler Plus Prestained Protein Ladder (Thermo Fisher Scientific) or Precision Plus Protein Prestained Standards (Bio-Rad, Hercules, CA, USA) were used as molecular weight markers. The following antibodies were used for immunoblotting: APOL6 (rabbit, Sigma, HPA029167; 1:1000), cGAS (rabbit, Cell Signaling, 15102 (D1D3G); 1:500), KPNA3 (rabbit, Thermo Scientific rabbit, A301-626A; 1:1000), CRM1 (rabbit, Cell signaling, D6V7N; 1:1000), Flag Tag Antibody (mouse, Thermo Scientific, MA1-91878, clone FG4R; 1:1000), Histone H3 (rabbit, Cell Signaling 5192 HRP Conjugate; 1:1000), TBP (TATA-binding protein) (mouse, Proteintech, 66166-1-Ig, Clone 2H3B2; 1:10000), HRP anti-β-actin Antibody (mouse, abcam, ab49900, clone AC-15; 1:10000), IFNβ (rabbit, Invitrogen, PA5-20390; 1:200), LaminB1 (rabbit, Cell Signalling, 2586 (D4Q4Z); 1:1000).

### Co-immunoprecipitation (Co-IP)

Cells were collected in ice-cold PBS in the presence of Phosphatase Inhibitors and nuclear protein extracts were prepared using the Active Motif Co-IP Sample Preparation Kit according to the manufacturer’s instructions. For each immunoprecipitation, 100–200 µg of nuclear protein was incubated with 1–2 µg of the relevant antibody against cGAS (E9G9G; #83623, Cell Signaling Technology; rabbit monoclonal) or KPNA3 (A301-626A, Thermo Scientific; rabbit). Immunoprecipitation was performed using Protein G Agarose Columns and a high-stringency immunoprecipitation buffer to reduce weak or nonspecific protein interactions as provided by the Motif Co-IP Sample Preparation Kit and according to the manufacturer’s instructions. The immunoprecipitated protein complexes were analyzed by SDS–polyacrylamide gel electrophoresis followed by western blotting, as described above. Blots were probed for APOL6 (Sigma rabbit, HPA029167; 1:1000), cGAS (D1D3G) (15102, Cell Signaling rabbit; 1:500), KPNA3 (A301-626A, Thermo Scientific rabbit, 1:1000),), or CRM1 (Cell signaling, D6V7N, rabbit; 1:1000) antibodies to assess the association of these proteins within the immunoprecipitated complexes. No-antibody controls were included for each immunoprecipitating antibody to assess nonspecific binding.

### Immunocytochemistry and confocal microscopy

For standard immunofluorescence, cells were fixed with 4% paraformaldehyde (PFA), washed with PBS, and permeabilized and blocked in 1% Triton X-100 supplemented with 0.1% normal donkey serum (NDS). Cells were incubated with primary antibody overnight at 4°C, followed by incubation with the appropriate secondary antibody for 2 hours at room temperature. For PDI staining, cells were fixed with 4% PFA, permeabilized with ice-cold methanol, and blocked with NDS prior to antibody incubation as above. Nuclei were counterstained with Hoechst 33342 at a dilution of 1:1000. Coverslips were mounted using Dako Fluorescence Mounting Medium (Agilent, Santa Clara, CA, USA).

The following primary antibodies were used: APOL6 (goat, Thermo Fisher Scientific, PA5-18979; 1:100 dilution), PDI (rabbit monoclonal, Cell Signaling Technology; 3501 (C8146) 1:100), cGAS (rabbit, Cell Signaling Technology: (D1D3G) (15102, 1:100), PanCK (mouse, Cell Signaling Technology; 4545 (C11); 1:100). The following Alexa fluorophore-conjugated secondary antibodies were used (Thermo Fisher): donkey anti-goat Alexa Fluor 594 (A-11058), donkey anti-rabbit Alexa Fluor 594 (A-21207), donkey anti-rabbit Alexa Fluor 488 (A-21206), donkey anti-mouse Alexa Fluor 647 (A-31571). Imaging was performed on a Zeiss LSM 880 upright confocal microscope using 488 nm, 594 nm, and 647 nm laser lines, with DAPI/Hoechst detection in the appropriate channel.

### Network Proximity Assay Protein Interactomics

Single-cell protein interactomics of epithelial and T cells from co-culture experiments was performed using the Proximity Network Assay (PNA) (Pixelgen Technologies, Stockholm, Sweden), as described by Karlsson et al.^29,31^. Briefly, cells in suspension were chemically fixed with paraformaldehyde to preserve the spatial organization of surface proteins. Fixed cells were blocked and incubated with a panel of antibody–oligonucleotide conjugates (AOCs) targeting the Proxiome Kit Immuno 155 panel, using the PROXIM001 kit (Pixelgen Technologies). Rounds of cell counting were performed using the LunaFX7 automated cell counter (Logos Biosystems). Two sequential rounds of pixelation with DNA pixels unique nanometre-scale DNA molecules produced by rolling circle amplification were performed to spatially tag neighboring AOCs and create spatial neighborhoods across the cell surface. Libraries were prepared, indexed, pooled equimolarly, and sequenced on a NovaSeq X (Illumina) at a depth of 250,000 reads/cell with 15% PhiX spike-in in a 2×150 bp paired-end configuration.

FASTQs were processed using the Pixelator software pipeline, which reconstructs cell surface protein spatial networks as graph-based representations per cell. The resulting output files were analyzed using the pixelatorR package (Pixelgen Technologies). Low-quality cells were removed using three sequential criteria: components with fewer than 8,000 antibody molecules, components with non-normal tau type, and cells with isotype control (mIgG1, mIgG2a, mIgG2b) fraction ≥ 0.002 (0.2%) to exclude cells with high non-specific antibody binding. Following quality control, data were normalized using the centred log-ratio (CLR) transformation in Seurat v5.4.0. Principal component analysis (PCA) was performed on highly variable markers, and batch effects were corrected in the PCA space using Harmony v1.2.3, with samples specified as batches. Graph-based clustering using the Louvain algorithm was performed on the first 10 principal components. Differential expression analysis identified cluster-specific markers, enabling manual annotation into three major cell types. Differential abundance analysis, proximity score analysis (Log2 Ratio) of pairwise co-localization, and differential clustering and co-localization analyses were performed using pixelatorR. Protein abundance, polarity, and pairwise co-localization was computed for each cell^31,80^.

### Co-culture of cancer cells with human T cells

Co-cultures were set up in 96 well plates (Nunc™ 96-Well Optical-Bottom Microplate, white, TC Surface). 10^4^ AGS cells were plated per well and treated with siRNAs as indicated. Peripheral blood mononuclear cells (PBMCs) were isolated from healthy donor blood by density gradient centrifugation using Ficoll-Paque separation medium (GE Healthcare, Chicago, IL, USA). T lymphocytes were purified using the EasySep Human T Cell Isolation Kit (Stem Cell Technologies, Vancouver, Canada). T cells were activated with Dynabeads Human T-Activator CD3/CD28 (Thermo Fisher Scientific) for 3 days according to the manufacturer’s protocol. Pre-activated or naïve T cells were then resuspended in fresh medium and co-cultured at a 1:1 ratio with AGS cells that had been transfected with siRNAs 48 hours prior. Co-cultures were maintained for a further 48 hours before downstream analyses.

### Cell viability assays

CellTiter-Glo and Calcein assays were used for cell viability assessment. CellTiter-Glo Luminescent Cell Viability Assay (Promega) was used according to the manufacturer’s instructions. Alternatively, cells were incubated with 1 µM Calcein AM (Thermo Fisher Scientific) in warm PBS for 2 hours at 37°C protected from light. The dye was removed, cells were washed in complete medium for 30 minutes at 37°C, followed by one wash with warm PBS, and 100 µl of RPMI-1640 was added per well. Fluorescence was measured at 520 nm using the GloMax Explorer System (Promega, Madison, WI, USA). In every case, blank-adjusted readings were calculated by subtracting the mean signal from media-only control wells.

### ELISA assays

Supernatants from monocultures or co-culture experiments were collected and centrifuged at 1,000 × g for 10 minutes at 4°C to remove cellular debris. For IFN-β ELISA, supernatants were collected from 24-well plates. IFN-β levels were quantified at 48 hours post siRNA transfection using the Human IFN-β ELISA kit (R&D Systems/Biotechne, DIFNBO) according to the manufacturer’s instructions. For perforin Elisa, supernatants from co-cultures in 96 well plates were pulled per condition and run in replicates. Perforin (PRF1) levels were measured as an indicator of cytotoxic T cell activity at 24 and/or 48 hours following co-culture set up using the Human Perforin ELISA Kit (Abcam, ab46068), according to the manufacturer’s instructions. For IFN-β and perforin quantification, results were normalized to the total protein concentration of the corresponding samples as indicated. Cytoplasmic 2′3′-cGAMP levels were assessed in cytoplasmic lysates collected at 19 hours post siRNA transfection using the 2′3′-Cyclic GAMP ELISA Kit (Thermo Fisher Scientific, EIAGAMP) according to the manufacturer’s instructions; equal protein concentrations were loaded across samples.

### Statistical analysis

All statistical analyses were performed using Excel and GraphPad Prism, Comparisons between two groups were performed using two-tailed unpaired Student’s *t*-tests with Welch’s correction to account for unequal variances. For experiments involving three groups (control, siRNA-1 and siRNA-2), each siRNA-treated group was compared with the common control group using Welch’s *t*-tests, with *P* values adjusted for multiple comparisons using the Holm method. Data are presented as mean ± standard deviation (s.d.) from a minimum of three replicates as indicated. *p* < 0.05 was considered statistically significant and thresholds are denoted as follows: *p ≤ 0.05, **p ≤ 0.01, ***p ≤ 0.001. Statistical approaches for bioinformatics analyses are detailed in the relevant Methods sections.

