## Supplementary Material for "APOL6 gates cGAS nuclear export to suppress anti-tumor immunity"

| | Adrenal | AML | Bladder | Breast | Colon | Esoph | Liver | Lung_AC | Lung-SC | Ovary |
|---|---|---|---|---|---|---|---|---|---|---|
| **Normal samples** | 190 | 407 | 30 | 403 | 274 | 418 | 225 | 486 | 476 | 133 |
| **Tumor samples** | 79 | 151 | 411 | 1097 | 469 | 161 | 371 | 524 | 501 | 374 |
| **pvalue** | 3.693-17 | 1.63e-37 | 9.34e-04 | 3.83e-01 | 2.53e-13 | 3.13e-53 | 3.46e-01 | 2.64e-15 | 1.63e-03 | 2.75e-03 |

| | Pancreas | Prostate | Rectum | Renal_CC | Renal_CH | Renal_PA | Skin | Stomach | Testis | Thyroid | Uterus_CS | Uterus_EC |
|---|---|---|---|---|---|---|---|---|---|---|---|---|
| **Normal samples** | 252 | 204 | 243 | 117 | 69 | 77 | 474 | 294 | 259 | 504 | 111 | 146 |
| **Tumor samples** | 177 | 498 | 166 | 535 | 65 | 289 | 103 | 375 | 156 | 502 | 56 | 547 |
| **pvalue** | 4.49e-58 | 2.54e-06 | 1.24e-10 | 1.24e-33 | 1.62e-05 | 1.68e-03 | 8.49e-77 | 2.02e-77 | 3.05e-49 | 2.41e-17 | 2.19e-09 | 4.31e-03 |

**Supplemental Table 1. *APOL6* gene expression across cancer types.** The number of normal and tumor tissue samples and the statistical significance of differential *APOL6* expression are shown for each cancer type. P-values were calculated using the Mann-Whitney U test as implemented in TNMplot. Data were obtained from TNMplot (https://tnmplot.com/analysis/), a platform for pan-cancer gene expression analysis (*Bartha & Győrffy, Br J Pharmacol, 2026*). AML, acute myeloid leukemia; Esoph, esophagus; Lung_AC, lung adenocarcinoma; Lung_SC, lung squamous cell carcinoma; Renal_CC, renal clear cell carcinoma; Renal_CH, renal chromophobe carcinoma; Renal_PA, renal papillary carcinoma; Uterus_CS, uterine carcinosarcoma; Uterus_EC, uterine endometrial carcinoma.

**Ref**: Áron Bartha, Balázs Győrffy (2026). TNMplot: An enhanced platform for pharmacological target identification through cross-stage and pan-cancer gene expression analysis. *Br J Pharmacol 183(11):2648-2659.*

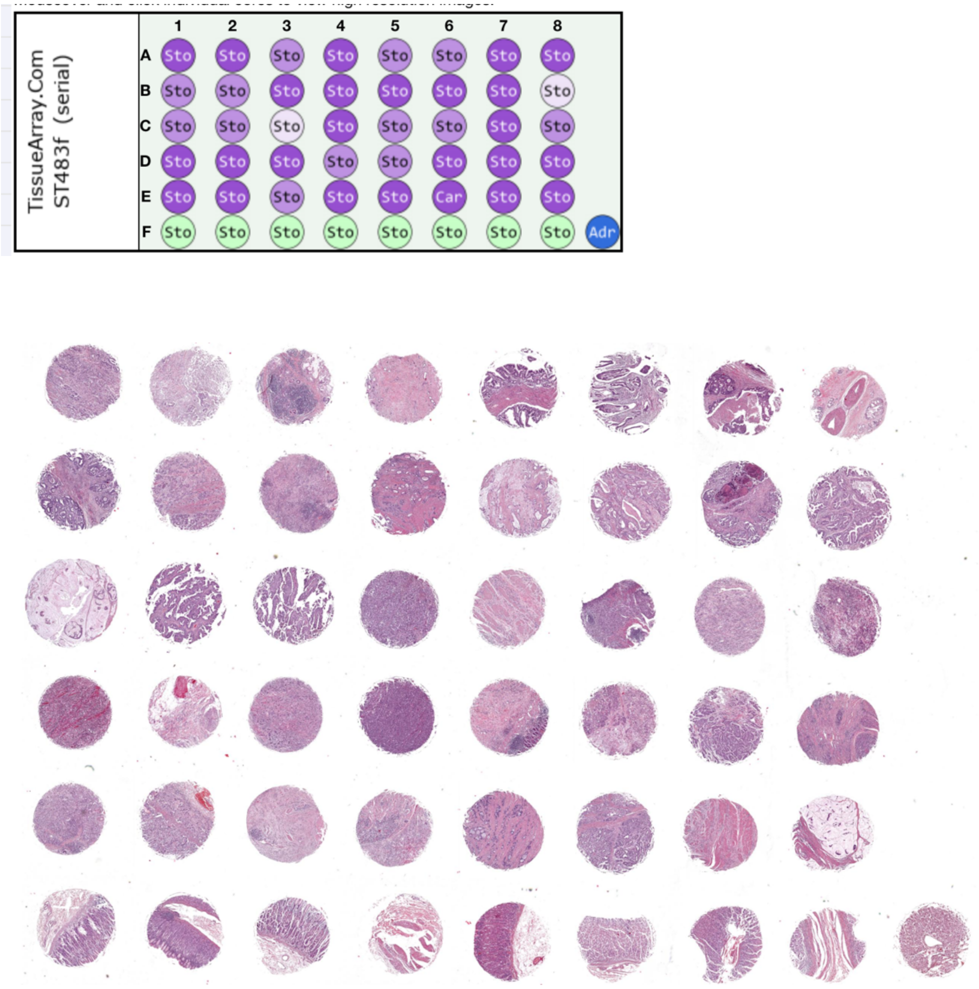

**Supplemental Figure 1. Tissue microarray (TMA) layout and hematoxylin and eosin (H&E) staining of gastric cancer specimens.** *(Top)* Schematic map of the commercially sourced TMA slide ST483f (TissueArray.com) showing the arrangement of cores across rows A–F and columns 1–8, comprising 48 cores in total. Purple cores represent tumor samples, with different shades of purple denoting different tumor stages as detailed in Supplemental Table 2; green cores represent normal gastric tissue. Five cores (A5, C7, D2, D5, and F8) were excluded from analysis due to tissue loss during the staining procedure, leaving 43 cores for analysis. *(Bottom)* H&E-stained images of all 43 evaluable TMA cores arranged in the order shown in the schematic map above. Multiplex immunofluorescence staining images for all cores have been deposited at the BioImage Archive (EMBL-EBI).; a representative example is shown in Figure 2 of the main text.

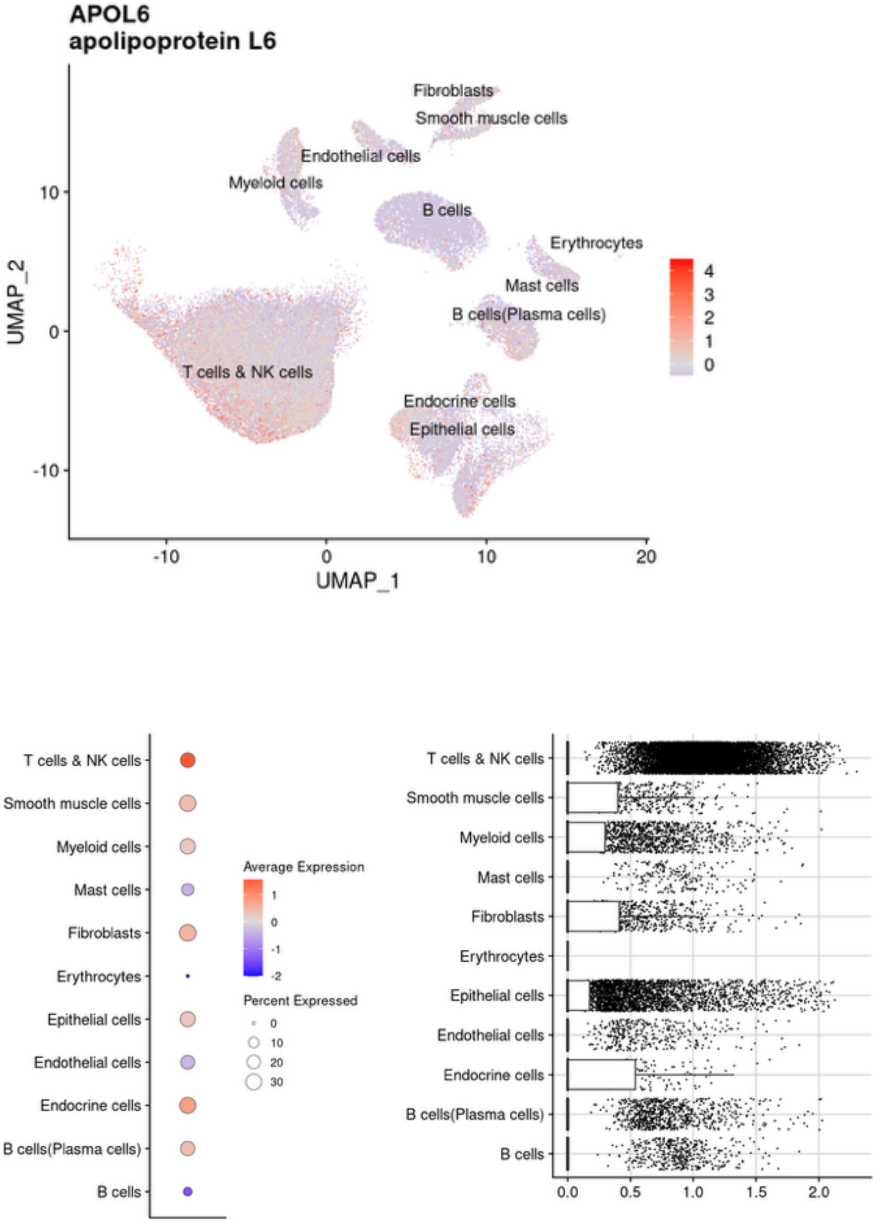

**Supplemental Figure 2. Single-cell RNA expression of *APOL6* in gastric cancer.** UMAP visualization of cell clusters identified within the tumor microenvironment of gastric cancer patient samples, colored by *APOL6* (apolipoprotein L6) RNA expression level (scale 0–4) *(top)*. *(Bottom left)* Dot plot showing average *APOL6* RNA expression (color, scale −1 to 1) and the percentage of cells expressing *APOL6* (dot size) across cell types. *(Bottom right)* Violin plot showing the distribution of *APOL6* RNA expression levels across cell types. Cell populations identified include T cells & NK cells, smooth muscle cells, myeloid cells, mast cells, fibroblasts, erythrocytes, epithelial cells, endothelial cells, endocrine cells, B cells (plasma cells), and B cells. Single-cell RNA expression data were obtained from Sun *et al., Nat Comm*., 2022.

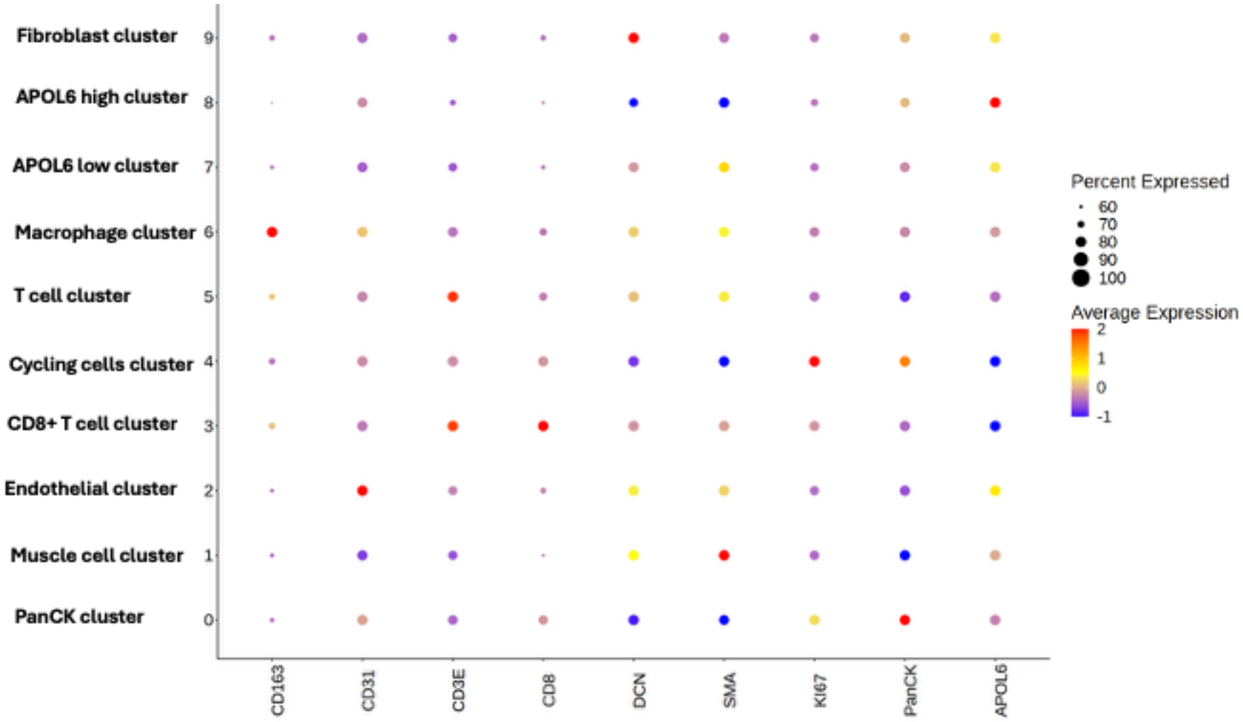

**Supplemental Figure 3. Clustering analysis of multiplexed gastric cancer tissue images.**

Dot plot showing average expression (color scale) and percent of cells expressing (dot size) each marker (CD163, CD31, CD3E, CD8, DCN, SMA, KI67, PanCK, APOL6) across ten clusters identified from multiplex immunofluorescence quantification of 43 gastric tissue samples (36 tumor, 7 normal controls). Clusters were manually annotated based on the marker(s) showing highest relative expression, corresponding to PanCK+ epithelial/tumor cells (cluster 0), muscle cells (SMA; cluster 1), endothelial cells (CD31; cluster 2), CD8+ T cells (CD8/CD3E; cluster 3), cycling cells (KI67; cluster 4), T cells (CD3E; cluster 5), macrophages (CD163; cluster 6), APOL6-low (cluster 7) and APOL6-high (cluster 8) subpopulations, and fibroblasts (DCN; cluster 9).

The APOL6-high cluster showed co-expression of PanCK, while the APOL6-low cluster was characterized predominantly by a-SMA expression; fibroblast and endothelial clusters showed appreciable APOL6 expression, whereas macrophage and T cell clusters showed minimal expression.

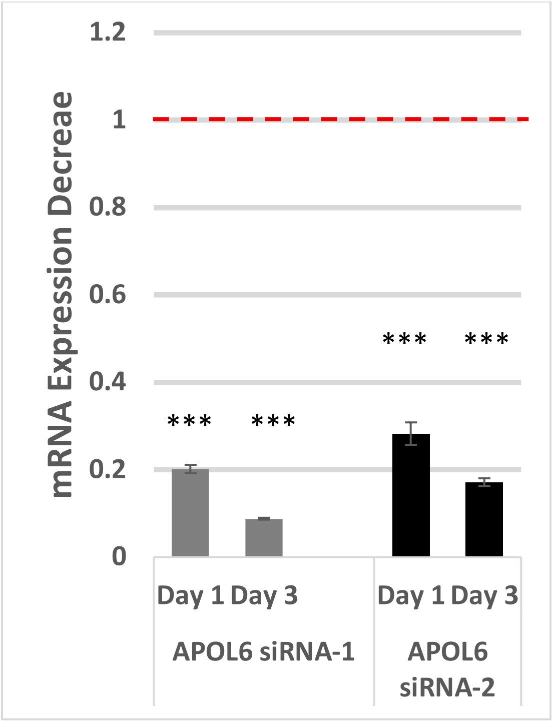

**Supplemental Figure 4. *APOL6* siRNA silencing efficiency in AGS gastric cancer cells.** Bar graph showing *APOL6* mRNA expression levels at Day 1 and Day 3 following transfection with two independent siRNAs (siRNA-1 and siRNA-2) in AGS gastric cancer cells. Expression is normalized to *GAPDH* and presented relative to the scrambled control (red dashed line, set to 1). Both siRNAs achieved significant knockdown at both time points. Data are presented as mean ± SD of $n = 3$ biological replicates. Statistical significance was determined by two-tailed, unpaired Student's t-test with unequal variances; *** $p < 0.001$.

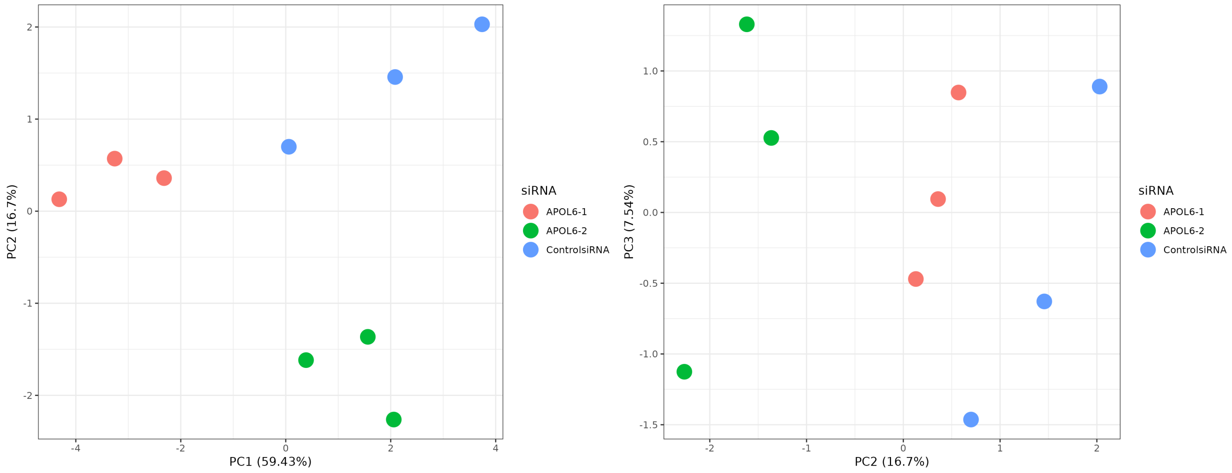

**Supplemental Figure 5. Principal component analysis (PCA) of RNA sequencing data following *APOL6* silencing in AGS gastric cancer cells.** PCA plots showing the transcriptomic separation between *APOL6* siRNA-1 (red), *APOL6* siRNA-2 (green), and control siRNA (blue) conditions at 2 days post-transfection (n = 3 biological replicates per condition). *(Left)* PC1 (59.43%) vs PC2 (16.7%); *(right)* PC2 (16.7%) vs PC3 (7.54%). RNA sequencing confirmed effective APOL6 knockdown, with siRNA-1 reducing *APOL6* expression to 38% of control levels (log2FoldChange = −1.39, padj = $5.64 \times 10^{-12}$) and siRNA-2 reducing expression to 62% of control levels (log2FoldChange = −0.69, padj = $2.54 \times 10^{-3}$). Differential expression analysis identified 3,698 and 830 differentially expressed genes (DEGs) in *APOL6* siRNA-1 and siRNA-2 conditions, respectively. The 295 DEGs shared between both siRNAs were used for downstream pathway enrichment analysis.

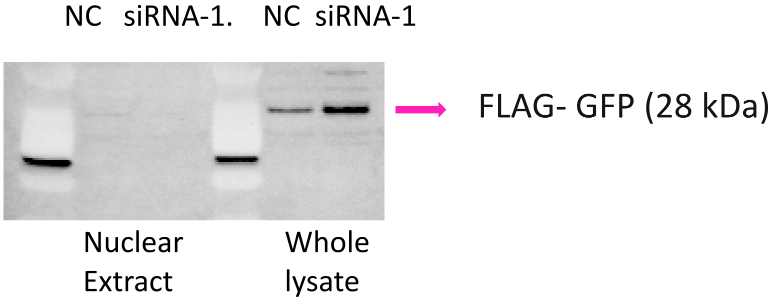

**Supplemental Figure 6. FLAG-GFP control construct in AGS gastric cancer cells.** Western blot showing FLAG-GFP expression detected by anti-FLAG antibody in nuclear extract and whole lysate fractions of AGS cells transfected with FLAG-GFP construct, under negative control siRNA (NC) or APOL6 siRNA-1 conditions. In the empty vector control, the FLAG-GFP fusion protein remains cytoplasmic and is absent from nuclear fractions.

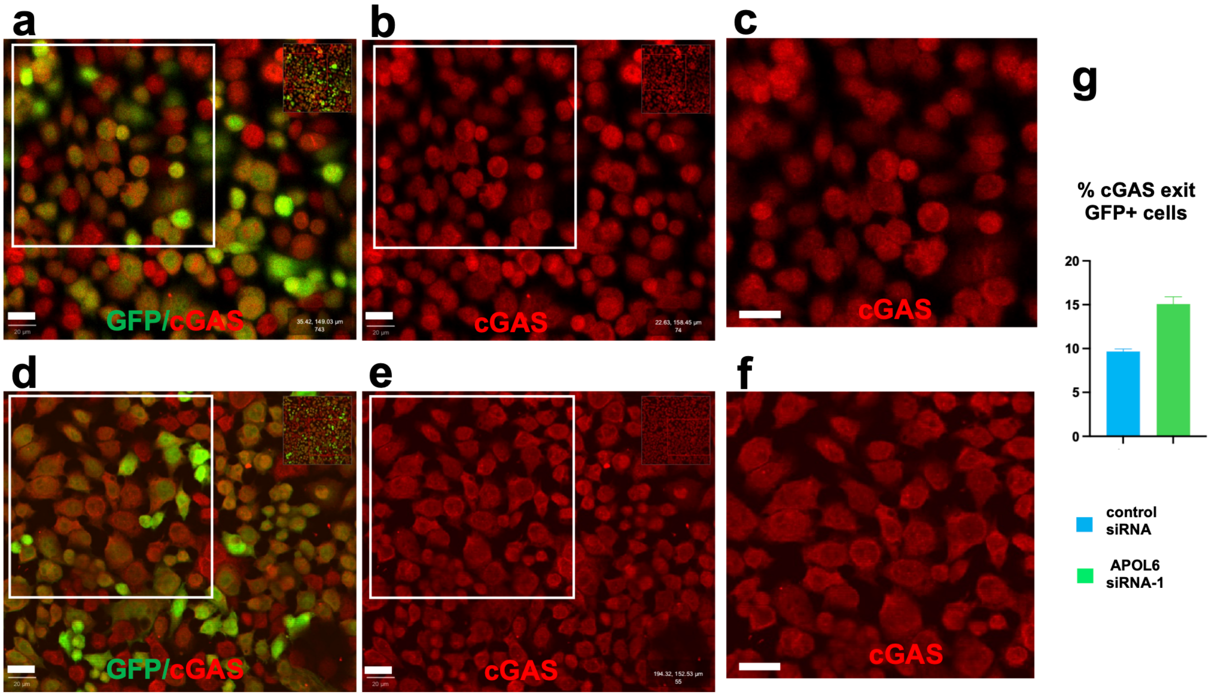

**Supplemental Figure 7. Quantification of cells displaying the cGAS nuclear exit phenotype in control and knockdown conditions in GFP+/control AGS cells**; Confocal immunofluorescence of cGAS localization (a–f) before (a-c) and after APOL6 silencing (d-f). c and f show high magnification of single-channel cGAS extracted from b and e respectively (white inserts). Data represent the mean percentage of GFP+ cells displaying the ‘cGAS exit’ phenotype calculated across n=2 imaging fields from one representative experiment. Control: 9.66% over total 465 analyzed cells; siRNA-1: 15.07% over total 521 analyzed cells. Scale bar: 20 µm.

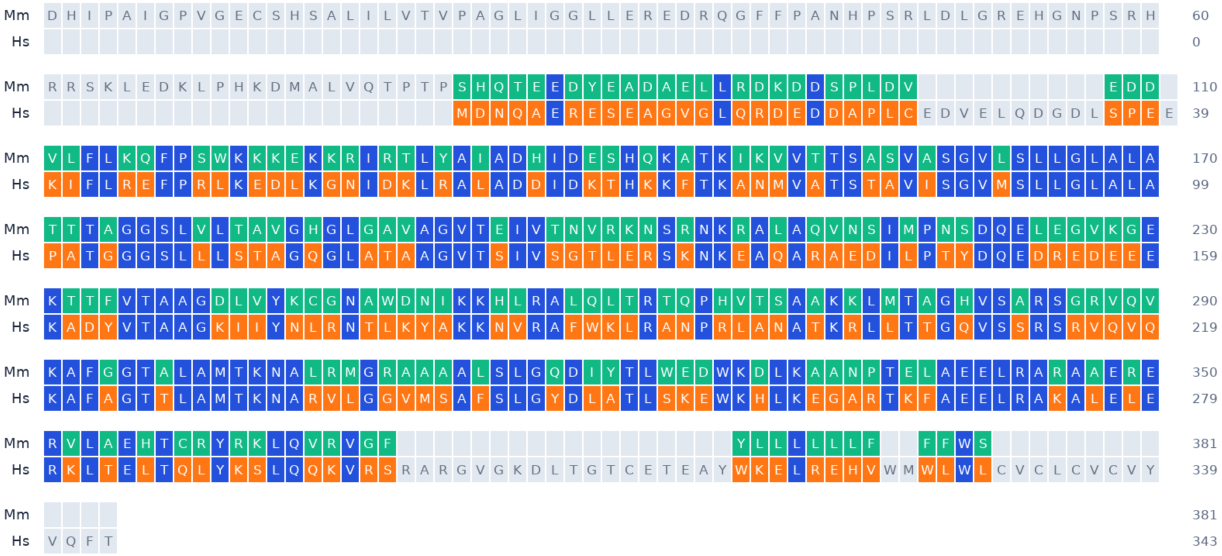

**Supplementary Figure 8. Human–mouse APOL6 protein sequence alignment.** Protein sequence alignment of human APOL6 (343 amino acids) and mouse Apol6 (381 amino acids) generated using Clustal Omega (v1.2.4) via UniProt. Identical amino acid residues are shown in blue, human-specific denoted in orange, mouse-specific denoted in green, and alignment gaps in grey. Residue numbers at the right indicate the cumulative amino acid position in each sequence. The alignment contains 138 identical positions (40.2% identity). Letters indicate amino acid codes.

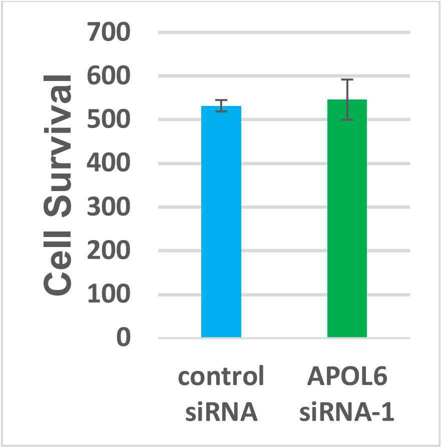

**Supplemental Figure 9. *APOL6* silencing does not affect cell survival at 4 days post-transfection in AGS gastric cancer cells.** Bar graph showing cell survival of AGS cells transfected with control siRNA *or APOL6* siRNA-1 or, measured by CellTiter-Glo luminescent cell viability assay at 4 days post-transfection. No significant difference in cell survival was observed between conditions, complementing the 2-day timepoint shown in Figure 6f. Data are presented as mean ± s.d. of n = 3 biological replicates.

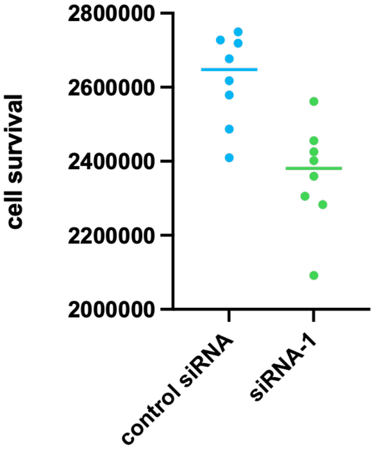

**Supplementary Figure 10. APOL6 knockdown sensitizes AGS cells to T-cell-mediated cytotoxicity in a partially HLA-compatible co-culture setting**. Cell viability assay following co-culture of control treated and APOL6-silenced AGS cells, with T cells isolated from a partially HLA-compatible healthy donor (one shared allele at HLA-A, HLA-C, and DRB1). (one representative experiment; Data are presented as mean ± s.d., two-tailed, unpaired Student t-test with unequal variances: $p=0.0014$).

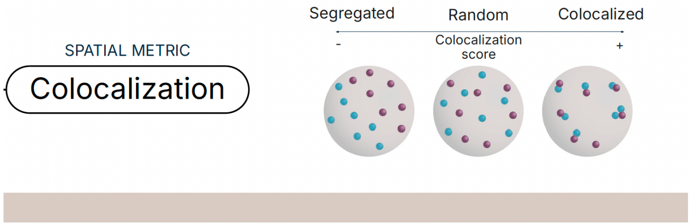

SPATIAL METRIC
Colocalization
Segregated
Random
Colocalized
-
Colocalization score
+

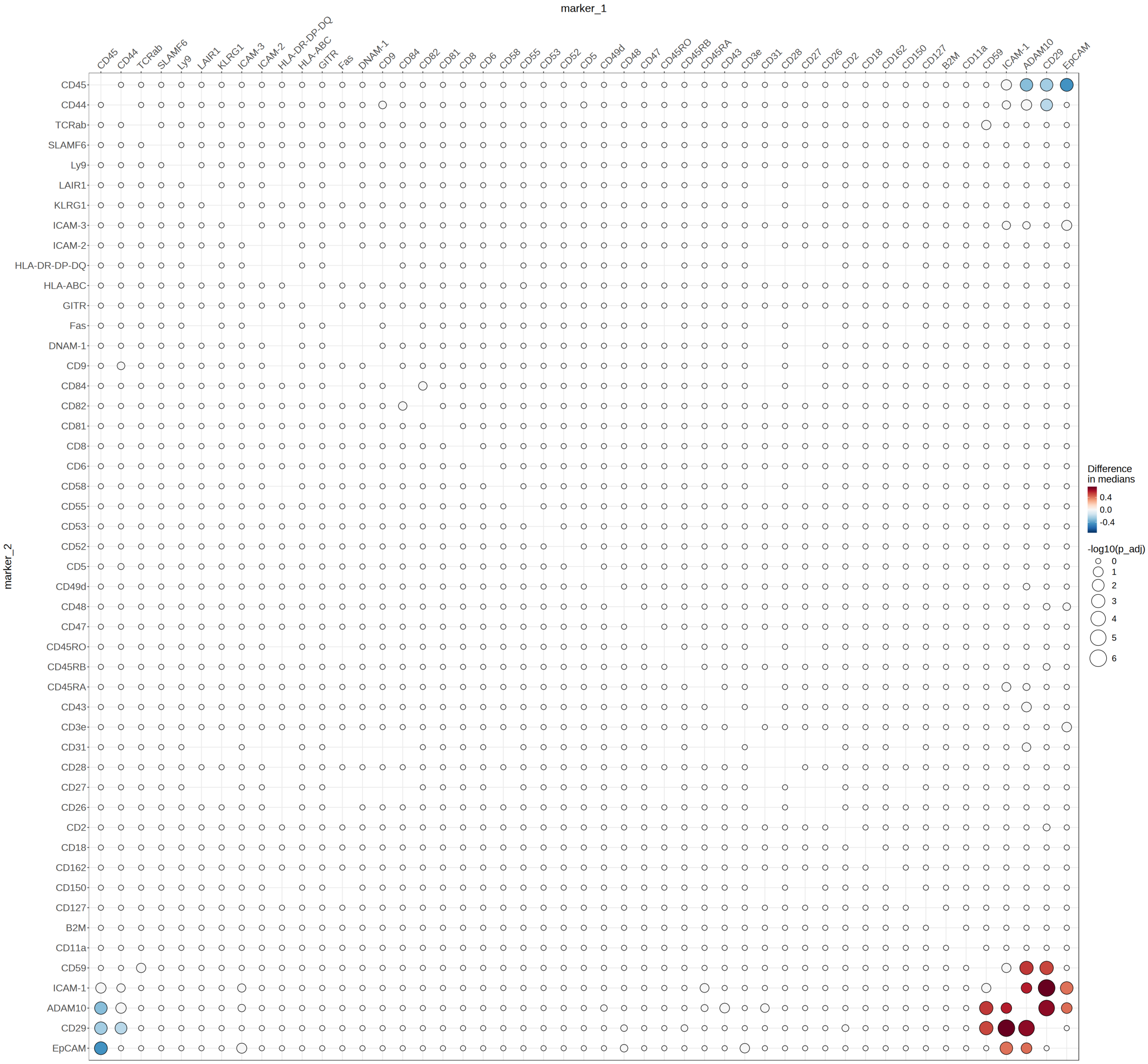

marker_1
CD45
CD44
TCRab
SLAMF6
Ly9
LAIR1
KLRG1
ICAM-3
ICAM-2
HLA-DR-DP-DQ
HLA-ABC
GITR
Fas
DNAM-1
CD9
CD84
CD82
CD81
CD8
CD6
CD58
CD55
CD53
CD52
CD5
CD49d
CD48
CD47
CD45RO
CD45RB
CD45RA
CD43
CD3e
CD31
CD28
CD27
CD26
CD2
CD18
CD162
CD150
CD127
B2M
CD11a
CD59
ICAM-1
ADAM10
CD29
EpCAM
marker_2
CD45
CD44
TCRab
SLAMF6
Ly9
LAIR1
KLRG1
ICAM-3
ICAM-2
HLA-DR-DP-DQ
HLA-ABC
GITR
Fas
DNAM-1
CD9
CD84
CD82
CD81
CD8
CD6
CD58
CD55
CD53
CD52
CD5
CD49d
CD48
CD47
CD45RO
CD45RB
CD45RA
CD43
CD3e
CD31
CD28
CD27
CD26
CD2
CD18
CD162
CD150
CD127
B2M
CD11a
CD59
ICAM-1
ADAM10
CD29
EpCAM
Difference in medians
0.4
0.0
-0.4
-log10(p_adj)
0
1
2
3
4
5
6

**Supplemental Figure 11. Differential pairwise marker colocalization in CD8 T cells following *APOL6* silencing in AGS gastric cancer co-culture.** Pixelgen membrane surface protein colocalization analysis is schematically illustrated (*top*). Bubble plots showing differential pairwise membrane marker colocalization between *APOL6* siRNA and control siRNA conditions, in CD8 T cells*)*, identified by unsupervised clustering of Pixelgen spatial profiling data. Each bubble represents a pairwise comparison between two membrane markers; bubble color indicates the difference in median colocalization scores (red, increased colocalization in *APOL6* siRNA condition; blue, decreased colocalization in APOL6 siRNA condition) and bubble size reflects statistical significance (log2-adjusted p-value). Analyses were performed using PixelatorR. CD8 T cells, as the primary mediators of tumor cell killing in the co-culture system, were selected for focused spatial analysis; proximity scores for selected marker pairs are shown in Figure 6.

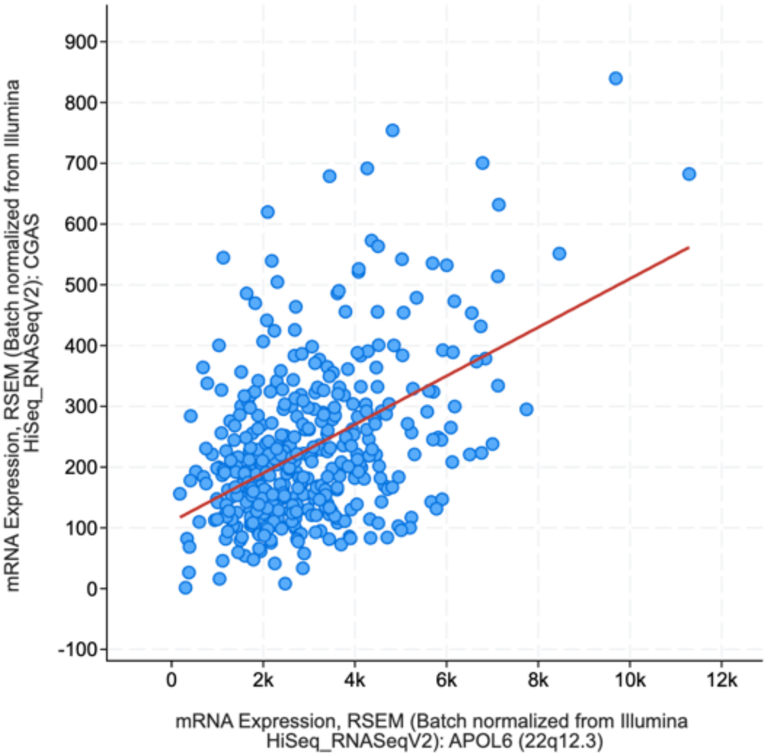

**Supplemental Figure 12. *APOL6* and *cGAS* mRNA expression are positively correlated in gastric adenocarcinoma.** Co-expression analysis of *APOL6* and *CGAS* mRNA levels (RSEM, batch normalized from Illumina HiSeq RNASeq V2) in 434 stomach adenocarcinoma (STAD) samples with mutation and copy number alteration data from the TCGA PanCancer Atlas, retrieved via cBioPortal. Each dot represents an individual tumor sample. A significant positive correlation was observed between *APOL6* and *CGAS* expression (Spearman $r = 0.34$, $p = 1.85 \times 10^{-12}$; Pearson $r = 0.45$, $p = 2.73 \times 10^{-21}$; $R^2 = 0.2$).

| Cycle # | Antibody | Reporter | Identifier | Source |
| --- | --- | --- | --- | --- |
| | blank | | | |
| | blank | | | |
| **Cycle1** | blank | | | |
| | CD163 | 069-Atto550 | AKYP0114 | AKOYA |
| | CD3 | 045-AF647 | AKYP0062 | AKOYA |
| **Cycle2** | CD31 | 001-AF750 | AKYP0047 | AKOYA |
| | CD8 | 026-Atto550 | AKYP0028 | AKOYA |
| | PDL1 | 043-AF647 | 58433SF | Cell Signaling Technology |
| **Cycle3** | | | | |
| | GranzymeB | 041-Atto550 | | |
| | CD4 | 003-AF647 | 232174 | AKOYA |
| **Cycle4** | | | | |
| | Decorin | 005-Atto550 | ab277636 | Abcam |
| | FoxP3 | 031-AF647 | AKYP0102 | AKOYA |
| **Cycle5** | a-SMA | 013-AF750 | AKYP0081 | AKOYA |
| | Ki67 | 047-Atto550 | B56 | AKOYA |
| **Cycle6** | PanCK | 019-AF750 | AKYP0053 | AKOYA |

**Supplemental Table 3.** Imaging cycles, antibody–reporter pairings, and catalogue identifiers are detailed for multiplex immunofluorescence stainings on the Phenocycler Fusion.
